# Dysregulation of RNA splicing as a rescuable hallmark of disease vulnerability in SCA3

**DOI:** 10.64898/2026.11.30.768684

**Authors:** Jacen Emerson, Benjamin D. Carr, Brianna S. Nelthrope, Juan P. Mato, Hayley S. McLoughlin, Hannah K. Shorrock

## Abstract

Spinocerebellar ataxia type 3 (SCA3) is the most common dominantly inherited ataxia and one of the most prevalent diseases caused by a polyglutamine repeat expansion. Although the disease-associated protein ATXN3 is ubiquitously expressed, SCA3 pathology preferentially affects select regions and cell types. Recent work has established widespread disruption of alternative splicing as a pathological feature of the polyglutamine ataxias, including SCA3. However, understanding the significance of alterations requires identifying the affected cell types, characterizing their longitudinal progression, and determining whether normal splicing can be restored by reducing the mutant ATXN3 burden. Here, address these knowledge gaps through analysis of alternative splicing in the cerebellum of SCA3 patients and two distinct mouse models of SCA3.

Our splicing analysis revealed extensive splicing changes in postmortem SCA3 patient cerebellum, with enrichment in functional pathways and cell types known to be dysregulated in SCA3. To identify conserved splicing alterations relevant to disease mechanism, we next performed splicing analysis in a knock-in mouse model of SCA3 at mid-stage disease. This analysis revealed dysregulated splicing events affecting genes enriched in neurons and oligodendrocytes. We then examined the longitudinal progression and therapeutic responsiveness of splicing changes in the YACQ84 transgenic mouse model of SCA3. Longitudinal analysis supports RNA splicing changes as an early and progressive pathology, with hundreds of dysregulated cerebellar splicing events emerging in oligodendrocytes, Purkinje cells, and deep cerebellar nuclei before widespread changes in gene expression. Anti-*ATXN3* antisense oligonucleotide treatment in these mice at early-stage disease has previously been shown to rescue motor impairments and molecular pathology; here, we show that ASO treatment also rescues RNA splicing changes in vulnerable cell types. Finally, to begin elucidating a putative mechanism connecting mutant ATXN3 and splicing dysfunction, immunofluorescence staining for RBM45 in SCA3 mouse cerebellar tissue revealed nuclear aggregation of RBM45, akin to other neurodegenerative spliceopathies.

These studies demonstrate that RNA splicing changes are a conserved pathology present across vulnerable cell types in SCA3. Further, by demonstrating the rescuability of alternative splicing in SCA3 and identifying a possible mechanistic link between mutant ATXN3 and splicing dysregulation these studies emphasize the importance of considering RNA splicing when developing treatments for SCA3.

## Introduction

Spinocerebellar ataxia type 3 (SCA3; Machado-Joseph disease) is the most common dominantly inherited ataxia worldwide caused by a CAG repeat expansion in *ATXN3*, which encodes an expanded polyglutamine tract in ATXN3^1–3^. Although *ATXN3* is broadly expressed, mutant ATXN3 drives deleterious effects within select vulnerable regions of the nervous system, with prominent involvement of the cerebellum, brainstem, and spinal cord, leading to progressive impairments in balance, coordination and gait^4–11^. Disease-modifying therapies remain unavailable, in part because the molecular events linking mutant ATXN3 to region- and cell-type-specific degeneration are incompletely defined.

While SCA3 is classically framed as a toxic gain-of-function disorder driven by mutant ATXN3 accumulation, mounting evidence across repeat expansion diseases indicates that transcriptome dysregulation is an early and pervasive component of pathogenesis^12,13^. In myotonic dystrophy aberrant RNA processing, particularly dysregulation of alternative splicing, directly links the repeat expansion to cellular dysfunction and has yielded clinically informative biomarkers^14–17^. Analogously, recent studies in CAG repeat expansion diseases have identified widespread alternative splicing defects as a shared transcriptomic hallmark, detectable across brain regions and in multiple model systems^18–27^. Importantly, splicing alterations in the SCAs are enriched in pathways repeatedly implicated in ataxia biology, including synaptic function, cytoskeletal organization, RNA metabolism and ion transport, and are highly represented in cerebellar cell populations that are vulnerable in disease^18,20,24,26,27^. Collectively, these findings raise the possibility that alternative splicing is not merely a downstream correlate of neurodegeneration but instead marks early disease biology and may contribute to selective cellular vulnerability.

Despite this progress, key gaps limit our ability to interpret splicing dysregulation in SCA3. First, the extent to which splicing abnormalities observed in mouse models reflect the human cerebellum, one of the most disease relevant ataxia regions, has not been comprehensively defined. Second, the temporal dynamics of alternative splicing relative to differential gene expression and motor phenotypes remain unclear, particularly at early stages when therapeutic intervention is most likely to be effective. Third, it is unknown whether the SCA3 splicing phenotype is mechanistically coupled to mutant ATXN3 burden such that it can be reversed by target lowering approaches, which would position splicing events as pharmacodynamic biomarkers. Finally, while neuronal dysfunction is central to SCA3, increasing evidence points to disease relevant contributions from non-neuronal populations, including oligodendrocytes (ODCs)^28–31^; whether conserved splicing changes illuminate such cell type vulnerabilities has not been systematically tested.

Here, we address these gaps by analyzing alternative splicing in (i) postmortem human SCA3 cerebellum, (ii) a SCA3 knock-in (KI) model at mid-stage disease, and (iii) the YACQ84 (Q84) transgenic model across early-, mid- and late-stage disease. We determine whether splicing abnormalities are reversible by treating Q84 mice with an anti-*ATXN3* antisense oligonucleotide (ASO) previously shown to reduce mutant ATXN3 burden, decrease pathology, and rescue behavioral phenotypes^31–33^. Across these complementary datasets, we identify extensive and progressive splicing dysregulation in SCA3, demonstrate that splicing changes emerge even when differential gene expression is minimal, and show that a large fraction of alternative splicing is rescued by lowering mutant ATXN3 levels. Taken together, the data presented here establishes dysregulation of alternative RNA splicing as a therapeutically responsive, key molecular mechanism of SCA3 neurodegeneration.

## Materials and methods

### Human Samples

Human postmortem frozen cerebellum tissue from SCA3 and control (cause of death not CNS related) patients was acquired from the University of Michigan Brain Bank. Sample details including sex, age, postmortem interval, and ATXN3 CAG repeat size in **Table S1.**

### Mouse Models

Experiments presented herein utilized heterozygous (*Atxn3*^Q300/Q6^) KI mice and WT littermate controls and homozygous YAC MJD84.2Q-C57BL/6 (Q84) transgenic mice and WT littermate controls (Jax Strain #012705)^34^. **Table S1** contains details on the genotype, sex, and age of all samples used in these studies. Sample sizes determined based on previous RNAseq studies. All animal procedures were approved by the University of Michigan Institutional Animal Care and Use committee and conducted in accordance with the United States Public Health Service’s policy on Humane Care and Use of Laboratory Animals. Mice were housed in a room with standard 12-hour light/dark cycles and food and water provided *ad libitum*.

### Mouse Genotyping

Mouse genotyping was completed via tail DNA isolated prior to weaning and confirmed postmortem, as previously described^29^. Q84 mice were genotyped via qPCR of the human *ATXN3* transgene using TaqMan primer probes (forward 5’-FAM-ACAGCAGCAAAAGCAGCAA-3’, reverse 5’-CCAAGTGCTCCTGAACTGGT-3’, probe CTGCCATTCTCATCCTC). KI mice were genotyped via PCR with primers flanking the endogenous mouse *Atxn3* CAG repeat, as previously described (KI forward 5’-TTCACGTTTGAATGTTTCAGG-3’, KI reverse 5’-ATATGAAAGGGGTCCAGGTCG-3’)^20^.

### Surgical Delivery of Antisense Oligonucleotides

ASO-5 (GCATCTTTTCATACTGGC) used in this study is a gapmer that targets human and mouse ATXN3 3’-UTR^32,33^. Mice were assigned to receive phosphate buffered saline (without Ca^2+^ or Mg^2+^) as a vehicle control (veh) or ASO-5, this assignment was blinded to the experimenter until analysis. Stereotaxic administration of ASOs into the right lateral ventricle was performed via ICV injection at 8-weeks of age as previously described^31–33^. A total of 700 µg of ASO-5 was injected in a total volume of 10 µL. Following surgery weight and cage activity were recorded for at least seven days.

### Tissue Collection

Brain tissue was collected from Q84 mice for immunofluorescence at approximately 24-weeks-old (mean ± SD = 24.61 ± 0.26 weeks), for immunoblot at approximately 16-weeks-old (16.00 ± 0.20 weeks), and at approximately 36-weeks-old from KI mice (36.38 ± 0.52 weeks). Mice were anesthetized with a lethal dose of ketamine-xylazine prior to transcardial perfusion with ice cold phosphate buffered saline. The right hemisphere of the brain was fixed in 4% paraformaldehyde for 24 hours and stored in 30% sucrose, while the left hemisphere was macrodissected into cortex, cerebellum, cervical spinal cord, and midbrain/diencephalon regions and flash frozen on dry ice for biochemical analysis.

### RNA Extraction and Library Preparation

Postmortem Human and PBS-perfused mouse cerebellar tissue were homogenized in RIPA buffer (Sigma Aldrich, R0278) with protease inhibitors (Sigma Aldrich 11836170001) using a Next Advance Bullet Blender. A 250 µL aliquot of the resulting lysate was used for RNA extraction. Lysate was combined with Trizol (Invitrogen, 15596018) before proceeding through the manufacturers protocol for RNA isolation with Qiashredder (Qiagen, 79654) and RNeasy Plus Mini Kit (Qiagen, 74134). Qubit RNA high sensitivity assay was used to obtain RNA concentrations (Thermo Fisher Scientific) and RNA quality was checked via capillary electrophoresis on a 5300 fragment analyzer (Agilent Bioanalyzer) using the RNA Analysis DNF-471 RNA kit (Agilent). Libraries were prepared from 200 ng of RNA using NEBNext Ultra II Directional RNA Library Preparation Kit for Illumina (NEB, E7765) with rRNA depletion (NEB, E7405) following manufacturer’s protocol with any deviations listed in **Tables S1**. Libraries were quantified using the NEBNext Library quantification kit for Illumina (NEB, E7630) and, quality checked via capillary electrophoresis on the 5300 fragment analyzer (Agilent Bioanalyzer) using the DNF-474 HS NGS kit (Agilent). Equal library quantities were loaded into a P4 Flowcell (Illumina, 20100992) and run on an Illumina NextSeq 2000. To increase read depth, the same libraries were sequenced on multiple independent flowcells. FASTQ files produced from sequencing proceeded to quality check and analysis.

### RNA Sequencing Analysis

Human postmortem and KI mouse FASTQ files were generated for these experiments following the above protocol. Q84 mouse FASTQ files were acquired using the NCBI Sequence Read Archive Explorer (GSE261670). For Q84 longitudinal analysis, 8- and 65-week samples were untreated while the 16-week mice received an ICV injection of saline at 8-weeks of age. These 16-week samples were then used as veh control samples in ASO studies. FASTQ files underwent quality assessment using FastQC (version 0.12.1). All data sets had sufficient read depth of at least 30 million paired end reads and were included in the study. Several samples were downsampled using seqtk (version 1.5-r133) to ensure comparable library sizes. FASTQ files were trimmed using fastp (version 1.3.6). For per-sample details on FASTQ file pre-alignment processing see **Tables S1**. FASTQ files from independent runs of the same libraries were concatenated using the *cat* Unix utility. FASTQ files were aligned to the GRCh38 human reference genome or GRCm39 mouse reference genome using STAR (version 2.7.10b)^35^. Differential gene expression analysis was performed in RStudio (version 2026.04.0+526, R version 4.5.0) using DESeq2 (version 1.46.0)^36^. Differentially expressed genes were determined using thresholds of Padj < 0.05, and |log2FC| > 1.5. Alternative splicing analyses were performed using rMATS (version 4.1.2)^37^. Significant splicing events were determined using thresholds of FDR < 0.01 and |ΔPSI| > 25% (human) and FDR < 0.05 and |ΔPSI| > 10% (mouse). Dysregulated skipped exon events were considered off-target if they were significantly differentially regulated between WT veh and Q84 ASO or Q84 veh and Q84 ASO mice (|ΔPSI|>0.1 and FDR<0.05) but showed no difference between WT veh and Q84 veh (|ΔPSI|<0.1 and P>0.1). Exon numbers were determined by counting from the first exon in Ensembl transcript 201 or matching coordinates to previous literature. Gene ontology analysis was performed using Metascape (v3.5.20260701)^38^. Cell-type specific analysis was performed with Python (version 3.11) and R (version 4.5.3). The whole mouse brain reference dataset^36^ (manifest 20260711) was accessed using the Allen Institute’s abc_cache_access Python package (version 1.3.1). Expression heatmaps were generated with the pheatmap R package (version 1.0.13).

### Immunofluorescence

PBS-perfused right brain hemispheres that were post-fixed and sucrose embedded were cryosectioned and stained as previously reported^29,31^. Briefly, 25 µm sections were washed overnight in PBS prior to antigen retrieval in 0.01 M sodium citrate buffer (pH 6.0) at 80 °C for 30 minutes. After antigen retrieval samples were blocked and stained using reagents from the M.O.M. immunodetection kit (Vector Laboratories, BMK-2202) and incubated in primary antibodies at 4 °C overnight. Primary antibodies include mouse anti-ATXN3 (1H9, 1:500; Millipore, MAB5360), rabbit anti-RBM45 (1:50; Millipore, HPA020448), and rat anti-NeuN (1:200; Abcam, ab279297). Sections were washed, stained with secondary antibody and DAPI, washed again, mounted, and coverslipped with Prolong Gold Antifade Reagent (Invitrogen, P36930). Fluorescent secondary antibodies all used at 1:1000 include Alexa Flour 488 goat anti-rabbit IgG (Invitrogen, A11008), Alexa Flour 568 goat anti-mouse IgG (Invitrogen, A11004), and Alexa Flour 647 goat anti-rat IgG (Invitrogen, A21247). Imaging was performed on a Leica Stellaris-5 confocal microscope with LAS X software. Approximately 20 µm z-stacks were taken with a 2 µm step size. Z-stacks were converted to max intensity projections for analysis with CellProfiler^39^. Nuclear RBM45 and ATXN3 protein levels were measured via fluorescent intensity within NeuN+ or NeuN- DAPI stained nuclei.

### Immunoblot

Brainstem protein samples from 16-week WT veh, Q84 veh, and Q84 ASO treated mice (20 µg) were resolved on 4-20% SDS-PAGE gels (Invitrogen, XP04200) and transferred to 0.45 µm nitrocellulose membranes. Total protein was visualized using direct blue (Sigma-Aldrich, 212407), membranes were blocked and then incubated overnight in primary antibody: mouse anti-total-Mag (1:5,000, Abcam, ab89780), rabbit anti-L-Mag (1:1,000, Cell Signaling Technologies, 9043S). Membranes were washed and incubated with the corresponding peroxidase conjugated secondary antibody (1:5,000, Jackson ImmunoResearch Laboratories). Visualization was accomplished using SuperSignal West Femto (Thermo, 34094) in a Syngene G:BOX Mini imaging system. Band intensities were quantified using ImageJ and normalized to Direct blue intensity between 20 and 100 kDa.

### Statistics

Statistical analyses were performed using Microsoft Excel, Graphpad Prism (11.0.0), and R (version 4.5.3). Principal component analysis (PCA) and rescue plots were generated in RStudio using ggplot2 (version 4.0.3). Graphs display the mean ± SEM with significance levels as follows: ns = not significant, * *p* < 0.05, ** *p* < 0.01, *** *p* < 0.001, or **** *p* < 0.0001.

## Results

### Widespread alternative splicing dysregulation distinguishes human SCA3 cerebellum despite limited gene expression changes

To establish the relevance of alternative splicing abnormalities observed in SCA3 mouse models to human disease, we performed bulk RNA sequencing of postmortem cerebellar samples from four individuals with SCA3 and six age-matched controls who died from non-neurological causes (**Fig 1A**). Libraries were prepared using ribosomal RNA depletion and paired end sequencing, yielding an average of 68.07 million reads per sample (standard deviation 23.35 million) (**Table S1**).

**Figure 1.**
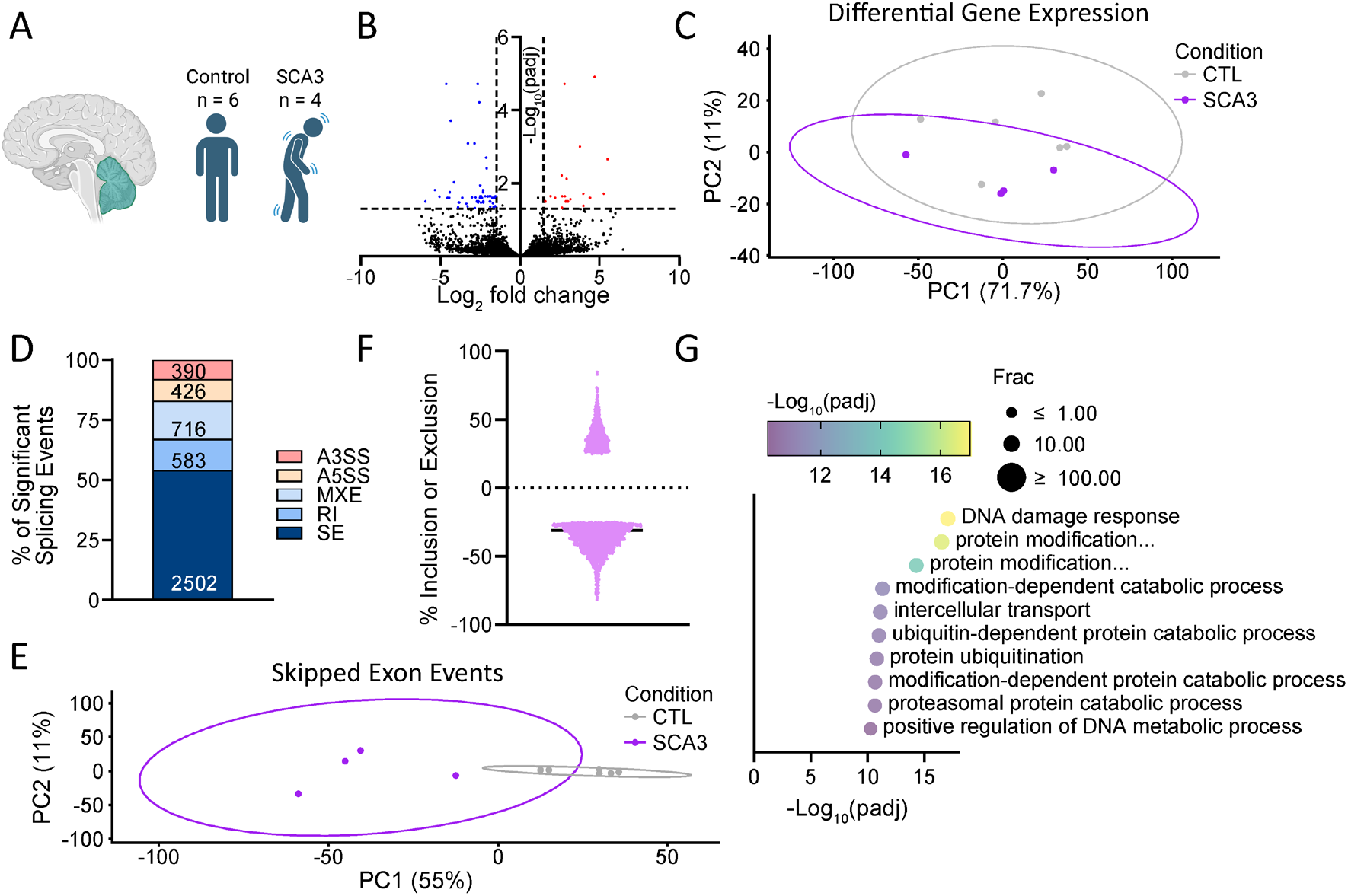
RNA splicing is severely altered in the SCA3 human cerebellum. **A)** Experimental schematic with sample sizes for control (CTL) and SCA3. **B)** Volcano plot showing differentially expressed genes (DEGs) between SCA3 and CTL cerebellar samples at padj < 0.05, and |Log2FoldChange| > 1.5. **C)** Principal component analysis (PCA) plot based on human cerebellar DEGs. **D)** Percentage of significant alternative splicing events including alternative 3’ splice site (A3SS), alternative 5’ splice site (A5SS), mutually exclusive exons (MXE), retained intron (RI), and skipped exon (SE) as a proportion of all significant splicing events in SCA3 patient postmortem cerebellum. **E)** Principal component analysis (PCA) plot based on significant skipped exon events in SCA3 and control patient cerebellum samples. **F)** Percentage of exon inclusion (positive) or exclusion (negative) for significant SE events. **G)** Top gene ontology (GO) terms derived from significant SE events in the SCA3 cerebellum (long GO terms abbreviated with … can be found in **Table S9**). (Significant events defined as FDR < 0.01 and ΔPSI > 25%)

We first assessed differential gene expression using threshold cutoffs of Padj < 0.05, and |log2FC| > 1.5. This analysis identified only 72 differentially expressed genes (DEGs), of which 52 were downregulated relative to control cerebellum (**Fig 1B**). Consistent with these limited gene-level changes, PCA showed poor separation between SCA3 and control samples (**Fig 1C**). The modest number of DEGs was similar to that observed in previously published cerebellum RNA-sequencing datasets from the YACQ84 mouse model expressing the full-length human mutant *ATXN3* transgene^29^. Thus, despite the prominent vulnerability of the cerebellum in SCA3, gene-level expression changes were relatively limited in this bulk dataset.

We next conducted, to our knowledge, the first analysis of alternative splicing in human SCA3 cerebellum. We identified 4,617 significantly dysregulated splicing events affecting 2608 genes with strict cutoffs of FDR < 0.01 and ΔPSI > |25%| (**Fig 1D**). Dysregulated events were detected across all five categories quantified by rMATS: alternative 3’ splice site (A3SS), alternative 5’ splice site (A5SS), mutually exclusive exons (MXE), retained intron (RI), and skipped exon (SE). SE events comprised the majority (54%) of all significant events, consistent with previous findings in vulnerable brain regions of SCA3 mouse models^18,20,24^. PCA based on significant SE events separated SCA3 and control cerebellum more clearly than gene expression changes (**Fig 1E**). Among significant SE events, exon inclusion and exclusion events were distributed relatively evenly, with a slight bias toward exclusion events (**Fig 1F**). The magnitude of these changes were also comparable: events with increased inclusion had an average ΔPSI of 38.35% and maximum of 84.9%, whereas events with increased exclusion had an average ΔPSI of 37.78% and maximum of 82%. Gene ontology (GO) analysis of genes affected by significant SE events revealed an enrichment for biological processes implicated in SCA3 pathogenesis, including DNA damage repair, ubiquitination, and protein metabolism (**Fig 1G**)^2,12,13^. Together this first characterization of alternative splicing in human SCA3 tissue establishes widespread RNA splicing dysregulation as a prominent molecular feature of the SCA3 cerebellum, even in the setting of limited DEGs. We therefore next used complementary mouse models to determine how early splicing is dysregulated in SCA3, and how splicing changes progress over the course of disease.

### Knock-in SCA3 mice reveal conserved splicing alterations in disease-relevant cerebellar cell types

We next examined whether the splicing dysregulation observed in SCA3 patient cerebella is conserved in a heterozygous KI SCA3 mouse model at mid-stage disease. Cerebella were collected at 36-weeks from four mice expressing one copy of the murine endogenous *Atxn3* allele with a hyper expanded 300 CAG repeat and four WT littermate controls (**Fig 2A**). As with the human data set, samples were prepared via ribosomal RNA depletion and paired end sequencing, resulting in an average of 52.8±14.2 million reads per sample (**Table S1**).

**Figure 2.**
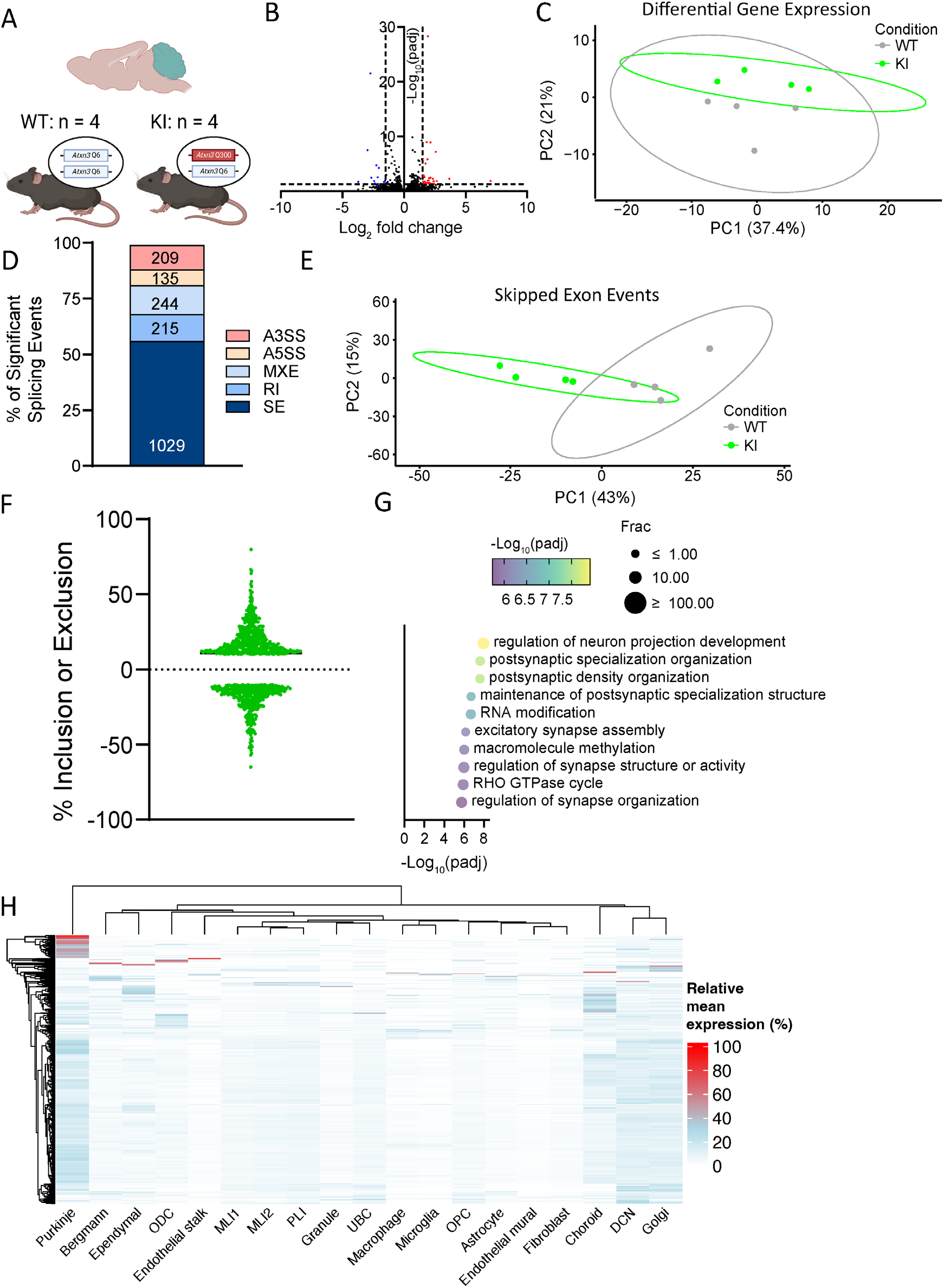
Splicing impairments are conserved in the cerebellum of an SCA3 knock-in mouse model. **A)** Experimental schematic with sample sizes for wildtype (WT) and knock-in (KI) mice. **B)** Volcano plot showing differentially expressed genes (DEGs) between WT and KI cerebellar samples at padj < 0.05, and |log2FoldChange| > 1.5. **C)** Principal component analysis (PCA) plot based on KI cerebellar DEGs. **D)** Percentage of significant alternative splicing events including alternative 3’ splice site (A3SS), alternative 5’ splice site (A5SS), mutually exclusive exons (MXE), retained intron (RI), and skipped exon (SE) as a proportion of all significant splicing events in KI mouse cerebellum. **E)** Principal component analysis (PCA) plot based on significant skipped exon events in KI and WT mouse cerebellum samples. **F)** Percentage of exon inclusion (positive) or exclusion (negative) for significant SE events. **G)** Top gene ontology (GO) terms derived from significant SE events in the SCA3 KI mouse cerebellum. **H)** Cell type enrichment of SE event genes in the KIQ300 mouse cerebellum. (Significant events defined as FDR < 0.05 and ΔPSI > 10%)

Differential gene expression was minimal in the KI mouse cerebellum with only 40 DEGs using significance cutoffs of Padj < 0.05, and |log2FC| > 1.5 (**Fig 2B**). In line with the human cerebellar sequencing data, PCA based on differentially expressed genes failed to differentiate WT and KI mouse samples (**Fig 2C**). Alternative splicing analysis in this dataset revealed much more dysregulation, with 1,832 significant misspliced events affecting 1,348 genes at FDR < 0.05 and ΔPSI > |10%| (**Fig 2D**). Significant events in this data set are present in all five event categories, with SE events making up a majority (56%). Due to SE events comprising the majority of dysregulated alternative splicing events, we focused on this event class and found that PCA analysis robustly separated KI and WT samples (**Fig 2E**). The 1,029 significantly misspliced SE events show a relatively even distribution between inclusion and exclusion events (**Fig 2F**) similar to previously published splicing data in SCA3^18,20,24^. Specifically, the inclusion event average ΔPSI was 20.24% and maximum ΔPSI 79.7%. Exclusion events had an average ΔPSI of 19.56% and maximum ΔPSI of 64.7%. KI mouse cerebellar splicing dysregulation was enriched predominantly in genes controlling synaptic function and organization, with a smaller cluster involved in RNA metabolism (**Fig 2G**). GO analysis revealed a slightly different, yet unsurprising, functional profile compared to our human dataset. Both GO analyses indicate splicing dysregulation affecting pathways known to be abnormal in SCA3 cerebellar tissue. It is likely that the differences seen are due to differences in disease progression, with the human data at end-stage and the mouse data at mid-stage disease.

Previous work from our lab has implicated alternative splicing biology in ODCs in the spinal cord and sensory neurons in the dorsal root ganglia. Considering these findings, we wanted to parse cell types vulnerable to splicing dysregulation in the SCA3 cerebellum. To do this we took the list of genes affected by dysregulated SE events in the KI mouse cerebellum and mapped their cell type expression based on the Allen Institute’s Brain Cell Atlas^40^ (**Fig 2H**). The presence of splicing events in genes highly enriched in a single cell type (>70% expression) across 7 cell types (Bergmann, Choroid, Endothelial stalk, Ependymal, Golgi, ODCs, and Purkinje cells) suggests RNA splicing changes are a relatively ubiquitous pathology in the SCA3 cerebellum. Interestingly, this analysis showed the most enrichment in Purkinje cell genes. This finding was relatively surprising as Purkinje Cells show significantly less pathology in SCA3 compared to others SCAs^41^. Whilst this data demonstrates widespread dysregulation of alternative splicing in a mid-disease stage SCA3 mouse model, we next wanted to confirm these changes in an independent SCA3 mouse model and track changes in splicing across the disease timecourse.

### RNA splicing deficits emerge early and progress in the YACQ84 SCA3 cerebellum

With goals to validate our KI mouse data and investigate the longitudinal progression of splicing change in the SCA3 cerebellum we performed splicing analysis on previously published data sets comparing the cerebellum and brainstem of Q84 transgenic SCA3 mice to WT littermates at early-stage (8-weeks), mid-stage (16-weeks), and late-stage (65-weeks) disease. The libraries from 4-6 samples per genotype (**Fig 3A, S1**) at each timepoint were prepared using polyA selection before undergoing paired end sequencing resulting in an average±standard deviation of 48.9±7.1, 52.0±4.6, and 54.5±4.1 million cerebellar reads at 8-, 16-, and 65-weeks, respectively (**Table S1**). We performed alternative splicing analysis on these data sets using significance cutoffs of FDR < 0.05 and |ΔPSI| > 10%.

**Figure 3.**
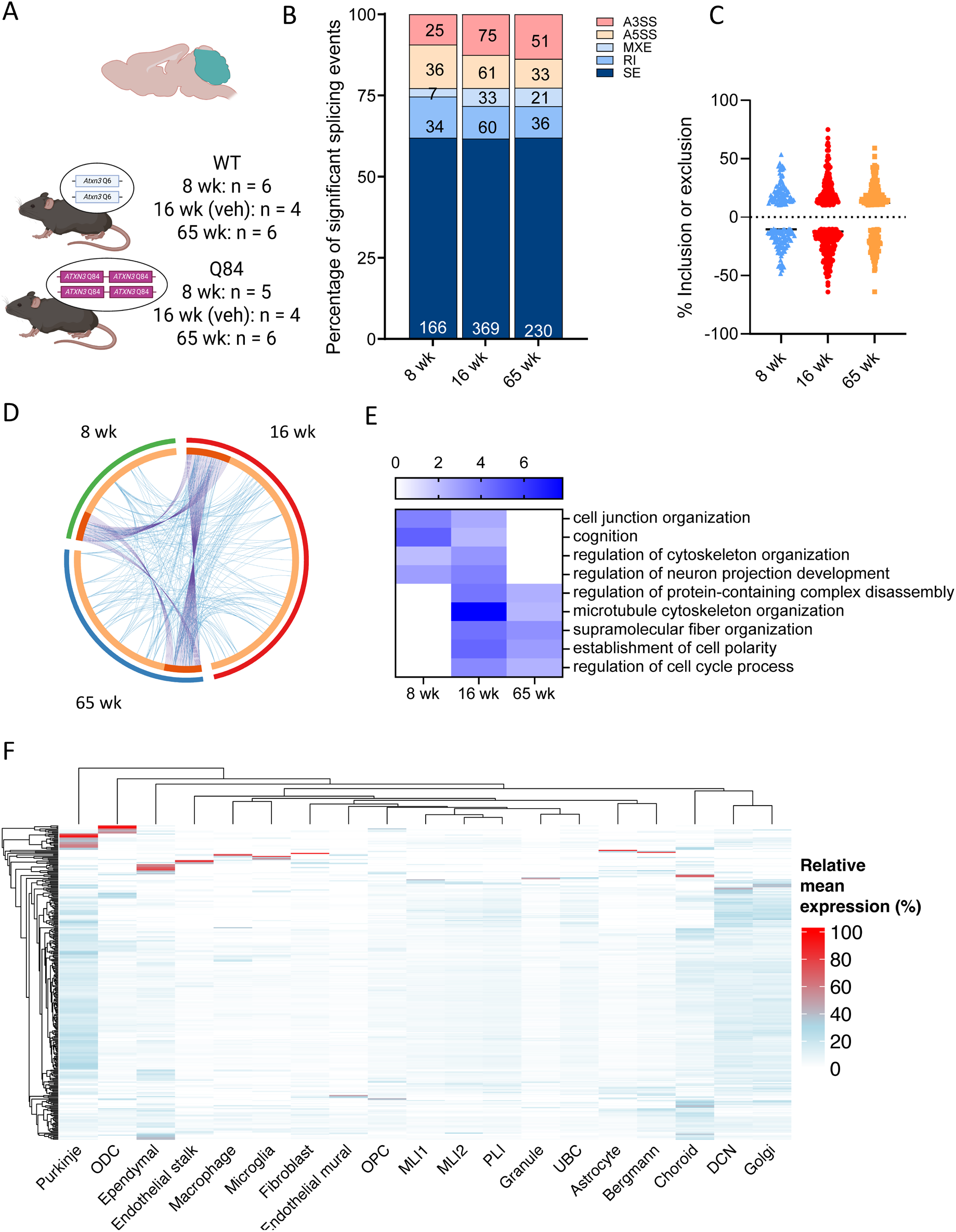
Prominent early and progressive splicing dysregulation is evident in SCA3 mouse cerebellum. **A)** Experimental schematic with sample sizes for wildtype (WT) and YACQ84 (Q84) mice at each timepoint. **B)** Percentage of significant alternative splicing events including alternative 3’ splice site (A3SS), alternative 5’ splice site (A5SS), mutually exclusive exons (MXE), retained intron (RI), and skipped exon (SE) as a proportion of all significant splicing events in 8-, 16-, and 65-week Q84 cerebellum datasets. **C)** Percentage of exon inclusion (positive) or exclusion (negative) for significant SE events in each dataset. **D)** Plot depicting gene overlap (purple lines) and functional overlap (blue) of SE event genes in all Q84 cerebellar data sets. **E)** Top gene ontology (GO) terms derived from significant SE events across all timepoints. **F)** Cell type enrichment of SE event genes in the 16-week Q84 mouse cerebellum. (Significant events defined as FDR < 0.05 and ΔPSI > 10%).

Across the five splicing event classes we found 268, 598, and 371 significant events at the early-, mid-, and late-stage timepoints (**Fig 3B**). Similar to our KI data and that previously seen in other SCA3 datasets^18,20,24^, SE events comprised the majority of significant events (57-59%) at all three timepoints in both cerebellum (**Fig 3B**) and brainstem (**Fig S1B**). Unexpectedly, the number of significant events increased from early- to mid-stage disease, where they peaked, before decreasing at late-stage disease. This trend directly opposes the DEG counts in these datasets which are minimal at early- (18) and mid-stage (39) before massively increasing at late-stage (408)^29^. These data indicate RNA splicing dysfunction precedes and has the potential to drive gene expression changes in the Q84 mouse model. This is consistent with previous data from SCA1 mouse models, solidifying splicing dysfunction as an earlier disease phenotype than differential expression in polyglutamine ataxias^18^.

Mirroring our human data, significant SE events showed a slight bias toward exclusion events at the early- and mid-stage timepoints before flipping to an inclusion bias at late-stage (**Fig 3C**). Significant SE events in the brainstem maintain this pattern only at early-stage disease, with no bias at mid-stage and a return to exclusion bias at late-stage disease (**Figure S1C**).

To further define the progression and functional implications of splicing dysregulation in the SCA3 cerebellum, we compared the genes impacted by significantly dysregulated SE events across all three timepoints. Metascape analysis revealed a limited gene overlap, but substantial functional overlap in both the cerebellum and brainstem (**Fig 3D, S1D**). GO analysis revealed biological processes including axon development and cytoskeletal function consistently affected by skipped exon events in the Q84 mouse cerebellum and brainstem (**Fig 3E, S1E**). These pathways are canonically dysfunctional in SCA3 and correspond well with those we found dysregulated in the SCA3 KI mouse cerebellum. Similar to the KI data, mid-stage cerebellar SE-affected genes were most enriched in Purkinje Cells, with 10 other cell types showing splicing changes in genes with >70% cell-type-specific expression (**Fig 3F**). Comparing enrichment data in Q84 mice across timepoints reveals an interesting dynamic where ODCs seem heavily affected by splicing changes at early- and mid-stage disease, but not at late-stage (**Fig 3F, Fig S2**). This change is also reflected by hierarchical clustering of cell types by splicing affected gene enrichment; oligodendrocyte precursor cells (OPCs) and ODCs do not cluster together at early- and mid-stage disease when ODCs seem more affected by splicing dysregulation but move together by late-stage disease when ODCs no longer show splicing dysregulation. These data prompt the need for future studies with methods more sensitive to cell type specific splicing changes to confirm the temporal progression of splicing changes from ODCs to Purkinje cells in the SCA3 cerebellum and define the underlying molecular mechanism.

### Aggregation of RBM45 identifies it as a candidate regulator of SCA3-associated splicing changes

To begin to identify possible molecular mechanisms underlying alternative splicing dysregulation in SCA3, we sought to assess a possible link between polyglutamine repeat expanded ATXN3 and RNA splicing. Unfortunately, the field currently lacks bioinformatic tools to accurately and precisely identify RNA binding proteins (RBPs) regulating observed splicing events. Thus, we combed the literature for putative RBPs involved in neurodegenerative diseases with toxic protein aggregation phenotypes. This yielded a list of RBPs that we further investigated for interesting connections to SCA3 pathology and the splicing biology observed thus far. We became interested in the RBP RBM45, a factor that both directly regulates splicing and facilitates recruitment of other factors to pre-mRNA^42^. In neurodegenerative diseases featuring toxic protein aggregation and splicing dysregulation, such as in amyotrophic lateral sclerosis (ALS), frontotemporal lobar degeneration with TDP-43 proteinopathy (FTD), and Alzheimer’s disease, RBM45 exhibits a striking nuclear and cytoplasmic aggregation phenotype^43^. Due to the accumulation of mutant ATXN3 in the nucleus in SCA3, we sought to investigate possible aggregation and accumulation of RBM45 in association with ATXN3 protein. Immunostaining for ATXN3, RBM45, and NeuN in the deep cerebellar nuclei (DCN) of our Q84 mice revealed punctate aggregation of nuclear and cytoplasmic RBM45 similar to that previously reported in other neurodegenerative disease tissue^43^(**Fig 4A-B**). RBM45 and ATXN3 intensities correlated in both neuronal (NeuN+) and non-neuronal (NeuN−) nuclei, suggesting that this pathology affects both cell populations (**Fig 4C**). While far more work needs to be done interrogating the molecular mechanisms connecting mutant ATXN3 and RNA splicing dysregulation in SCA3, this finding provides preliminary evidence of a sequestration pathomechanism driven by mutant ATXN3.

**Figure 4.**
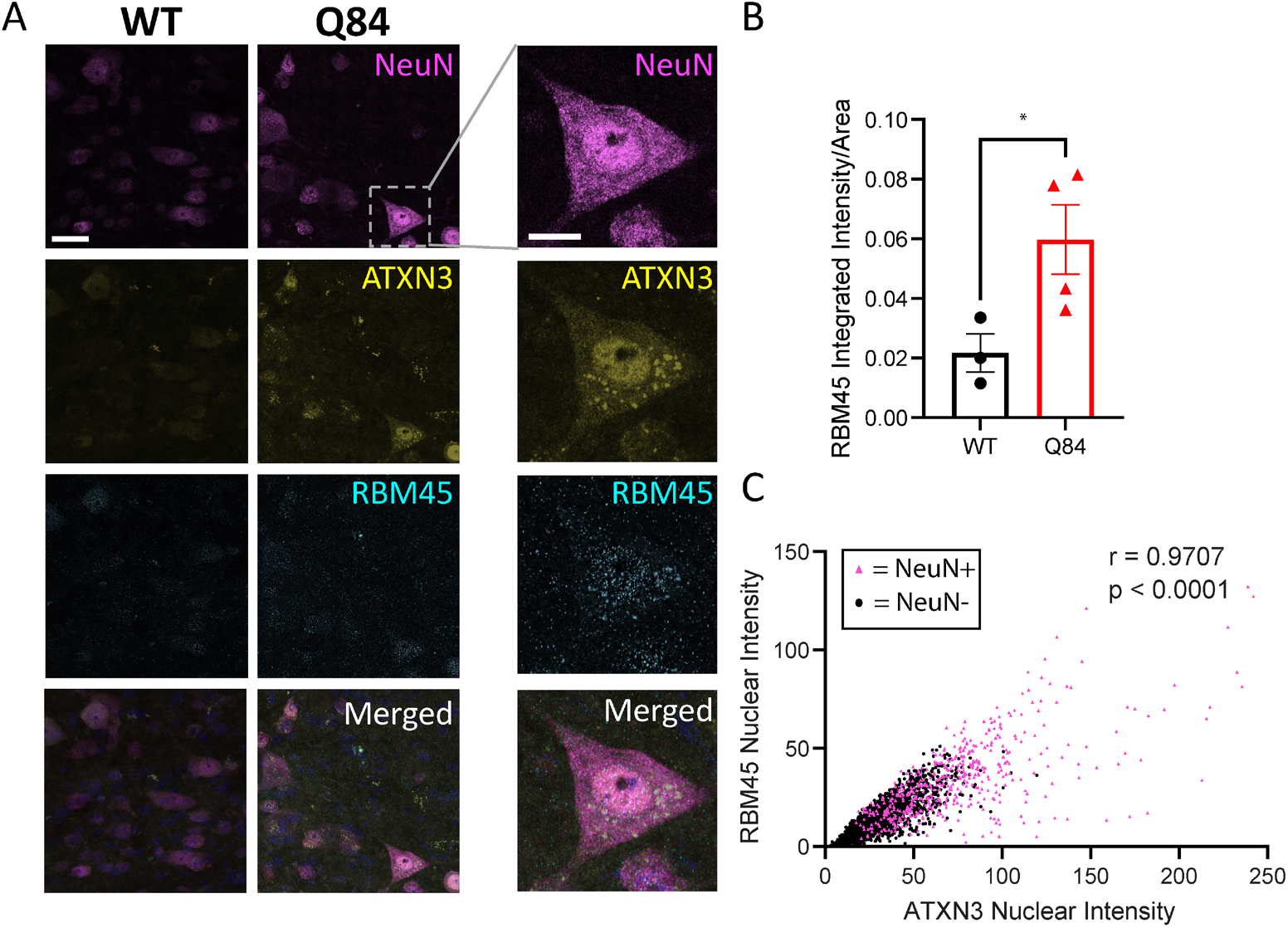
RBM45 is a putative mechanistic link between mutant ATXN3 and RNA splicing dysregulation in SCA3. **A)** Representative images showing RBM45 and ATXN3 nuclear aggregation in the nuclei of deep cerebellar nuclei (DCN) neurons in Q84 mice. Scale bar represents 25, 50 µm in low and high mag images, respectively. **B)** Quantification of RBM45 intensity in NeuN+ and NeuN- DAPI nuclei in the DCN of WT and Q84 mice (n=3-4 mice per group, T-test). **C)** Correlation of RBM45 and ATXN3 intensity in NeuN+ and NeuN- DAPI nuclei in the DCN of Q84 mice. (n=3-4 mice per group, Pearson correlation test).

### Splicing dysregulation is reversible following ATXN3-lowering therapy

Having established conservation of RNA splicing dysregulation across SCA3 mouse model and patient cerebellum, we moved to understand the mechanistic importance of this phenotype and its potential as a target engagement biomarker. To begin this process, we performed splicing analysis on previously published sequencing data from Q84 mice treated with an anti-*ATXN3* ASOs previously shown to alleviate pathology and motor impairments in these mice^31^. In this study, mice received an ICV injection of anti-*ATXN3* ASO or saline vehicle as a control (veh) at eight-weeks-old, and cerebellum and brainstem tissue collected at 16-weeks-old for sequencing analysis (**Fig 5A, 6A**). 16-week WT and Q84 vehicle mice are those analyzed as part of the time course analysis of Q84 mice (**Fig 3, S1**). As previously published, there were minimal DEGs (24 cerebellum, 37 brainstem) between WT and Q84 vehicle groups, which showed variable degrees of rescue by ASO treatment (**Fig 5B, S3A**). Importantly, however, less than ten genes showed differential expression between ASO treated Q84 and WT vehicle mice in both the cerebellum and brainstem (**Fig 5B, S3**), demonstrating a minimal off-target effect of anti-*ATXN3* ASO. Splicing changes were far more prevalent in these datasets. In the cerebellum, 598 events across all five categories were significantly changed between WT and Q84 vehicle mice, of which 384 (64%) were rescued by ASO treatment (**Fig 5C**). Of the 633 events significantly dysregulated in the brainstem of Q84 mice, 463 (73%) were rescued after ASO treatment (**Fig 6B**). To understand the biological importance of ASO rescued splicing we proceeded with analysis of individual event types. Generally, despite the smaller number of dysregulated events detected for non-SE event classes, the percentage of events rescued (58-82%) and function of affected genes for RI (**Fig S4, S5**), MXE (**Fig S6, S7**), A3SS (**Fig S8, S9**), and A5SS (**Fig S10, S11**) events mirrored that of the SE events (66% rescue). Thus, this data represents a broad rescue response across all classes of dysregulated alternative splicing following treatment with anti-*ATXN3* ASO.

**Figure 5.**
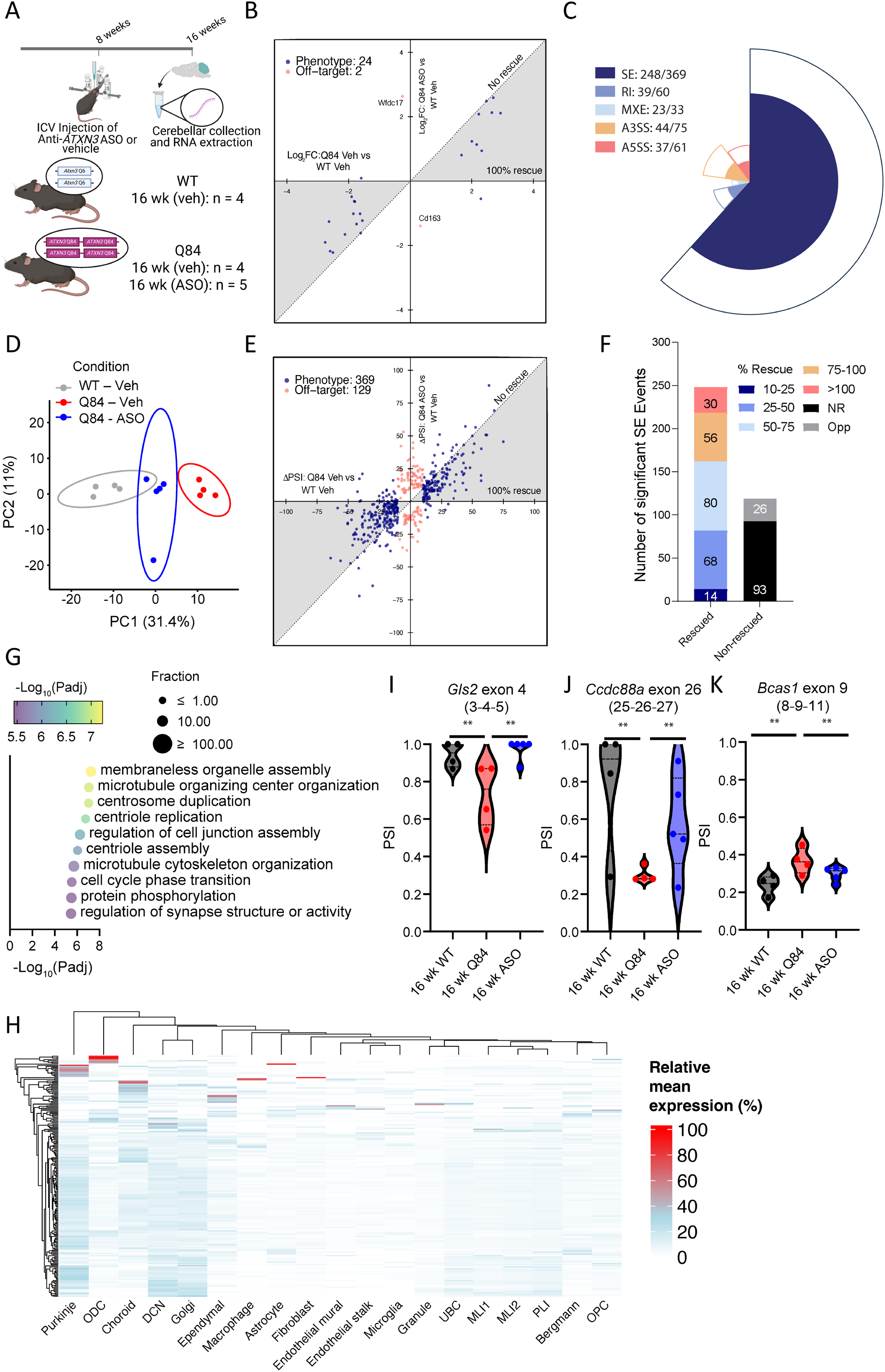
Anti-*Atxn3* ASO treatment Rescues RNA Splicing Changes in the cerebellum of transgenic SCA3 mice. **A)** Experimental schematic depicting timeline of anti-*ATXN3* ASO injection and cerebellar tissue collection and sample sizes for each experimental group. **B)** Plot comparing Log2FoldChange from WT veh vs Q84 veh and WT veh vs Q84 ASO comparisons depicts rescued versus off target DEGs in the cerebellum. **C)** Pie chart with outer area proportional to the total number splicing events significantly changed between WT and Q84 mice and inner area proportional to number of significant events rescued by ASO treatment in the cerebellum. **D)** Principal component analysis (PCA) plot based on significant skipped exon events in 16-week WT veh, Q84 veh, and Q84 ASO cerebellum samples. **E)** Plot comparing Q84 veh and WT ΔPSI and Q84 veh and Q84 ASO ΔPSI for cerebellar skipped exon events depicts rescued versus off target events. **F)** Bar plot categorizing SE events significantly dysregulated in Q84 veh cerebellum by whether ASO treatment rescued them and the percent rescue. **G)** Top gene ontology (GO) terms derived from ASO rescued cerebellar SE events. **H-J)** Violin plots depicting ASO rescued SE events enriched in deep cerebellar nuclei (H), Purkinje cells (I), or oligodendrocytes (J).

**Figure 6.**
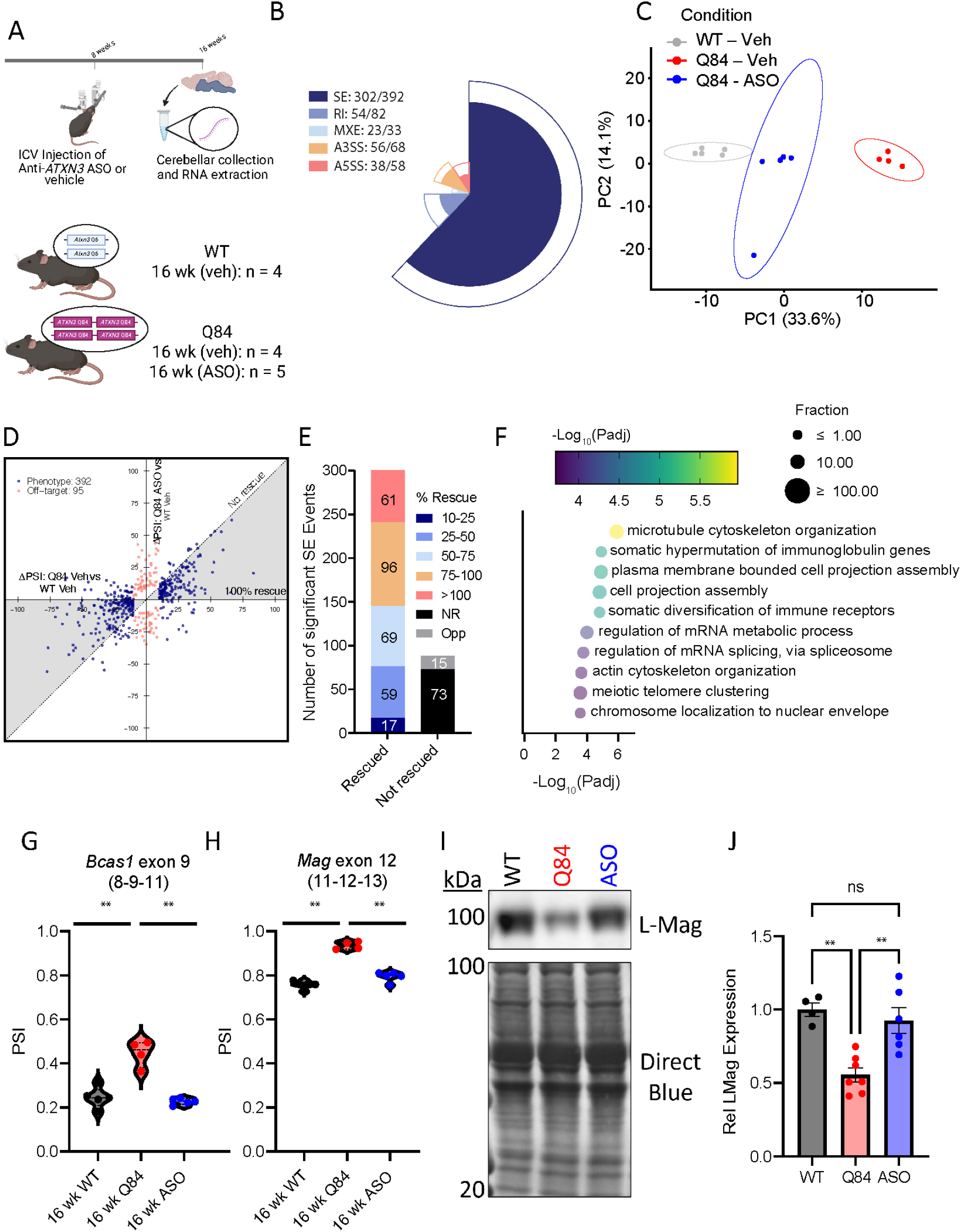
Anti-*Atxn3* ASO treatment Rescues RNA Splicing Changes in the brainstem/diencephalon of transgenic SCA3 mice. **A)** Experimental schematic depicting timeline of anti-*ATXN3* ASO injection and brainstem/diencephalon tissue collection and sample sizes for each experimental group. **B)** Pie chart with outer area proportional to the total number splicing events significantly changed between WT and Q84 mice and inner area proportional to number of significant events rescued by ASO treatment in the brainstem/diencephalon. **C)** Principal component analysis (PCA) plot based on significant skipped exon events in 16-week WT veh, Q84 veh, and Q84 ASO brainstem/diencephalon samples. **D)** Plot comparing Q84 veh and WT ΔPSI and Q84 veh and Q84 ASO ΔPSI for brainstem/diencephalon skipped exon events depicts rescued versus off target events. **E)** Bar plot categorizing SE events significantly dysregulated in Q84 veh brainstem/diencephalon by whether ASO treatment rescued them and the percent rescue. **F)** Top gene ontology (GO) terms derived from ASO rescued brainstem/diencephalon SE events. **G-H)** Violin plots depicting ASO rescued SE events enriched in oligodendrocytes. **I)** Representative western blot for L-Mag peptides in 16-week WT veh, Q84 veh, and Q84 ASO treated mice. **J)** Quantification of L-Mag peptides in 16-week WT veh, Q84 veh, and Q84 ASO treated mice (n = 4-7 mice per group, One-way ANOVA, **p<0.01).

Consistent with all event classes, PCA analysis of SE events in the ASO rescue datasets illustrates a partial rescue, with the ASO samples clustering between WT and Q84 vehicle groups (**Fig 5D**, **6C**). Plotting the delta PSI (dPSI) for WT versus Q84 and WT versus ASO comparisons visualizes the extent of SE rescue after ASO treatment (**Fig 5E**, **6D**). Quantitatively, with rescue defined as a 10% dPSI change toward WT and an absolute PSI between Q84 vehicle and ASO of at least 5%, 66% and 73% of significantly dysregulated SE events (248 and 302) were rescued by ASO in the cerebellum and brainstem, respectively (**Fig 5E-F**, **6D-E**). Considering the degree of rescue, a majority of rescued events in both the cerebellum (166) and brainstem (226) exhibited at least a 50% rescue. Importantly, only 129 events were detected as dysregulated between WT vehicle and ASO treated Q84 mice in the cerebellum, representing an off-target rate of 0.38% when compared to all detected alternatively spliced events (**Fig 5E**). In the brainstem there were only 95 off-target events, representing an off-target rate of 0.27% (**Fig 6D**). Events were classified in the opposite (Opp) group if they showed a dPSI change of at least 10% away from WT and an absolute PSI between Q84 vehicle and ASO of at least 5%. The remaining events (less than 10% dPSI between Q84 vehicle and ASO or an absolute PSI between Q84 vehicle and ASO less than 5%, were defined as not rescued (NR). The total number of SE events in the not rescued (93 in the cerebellum, 73 in the brainstem) and opposite effect (26 in the cerebellum, 15 in the brainstem) categories made up about one third the events (**Fig 5F**, **6E**), which is in line with splicing analysis previously performed for a SCA1 mouse model after anti-*Atxn1* ASO treatment^18^.

We next took the lists of genes affected by ASO rescued SE events and ran GO analyses to define the biological implications of this rescue. In the cerebellum, the resulting GO terms indicated rescue of splicing induced dysfunction in cytoskeletal function, protein metabolism, and synaptic function (**Fig 5G**). Excitingly, this covers biological processes implicated in splicing dysfunction across all our datasets. In the brainstem/diencephalon, rescued SE event genes were enriched in GO terms related to the cytoskeleton, RNA metabolism, and immune function (**Fig 6F**). As the only term not seen across our cerebellar datasets, immune function stands out in this brainstem/diencephalon dataset. Previous work showed rescue of neuroinflammation after anti-*ATXN3* ASO treatment in these mice, but this is the first evidence relating this inflammation to splicing dysregulation^32^. Considering that this ASO also rescues motor impairments, ODC maturation impairments, neuroinflammation, and nuclear ATXN3 aggregation in Q84 mice, there is correlative support for splicing biology as a putative mechanistic driver of SCA3 neurodegeneration.

Cell type enrichment analysis of the ASO rescued SE event genes in the cerebellum highlighted ODC, Purkinje cell, and DCN rescue (**Fig 5**). Unfortunately, due to the way we dissect the brainstem/diencephalon we could not perform such an enrichment analysis on that dataset. In the DCN genes such as *Gls2*, a mitochondrial enzyme, show splicing dysregulation (**Fig 5H**). There is literature support for dysregulation in bioenergetic processes and metabolism in the SCA3 cerebellum that could be tied to splicing changes in genes like *Gls2*^44^. Purkinje cell enriched genes with rescued splicing events in SCA3 include cytoskeletal related genes such as *Cdcc88a* (**Fig 5I**). These cytoskeletal genes show splicing dysregulation in the SCA1 cerebellum, where there are also splicing changes in ion channel genes such as *Kcnma1* and *Itpr1* that are not affected in the SCA3 cerebellum^18^. These differences in Purkinje cell splicing deficits in SCA1 and SCA3 correspond well to the much more severe dysregulation of Purkinje cells in SCA1. The rescue of splicing events in ODC enriched genes in the cerebellum is particularly interesting in light of the ASO rescue of ODC maturation^31^. In particular, ASO treatment rescues cerebellar and brainstem/diencephalon splicing changes in *Bcas1*, a gene involved in ODC maturation that we have previously shown to be mis spliced in the SCA3 spinal cord and in the cerebellum of several polyglutamine repeat expansion SCAs^18,20^ (**Fig 5J**, **6G**). Unfortunately, the molecular implications of alternative splicing in *Bcas1* have yet to be interrogated. We did find an ASO rescued, ODC related splicing event with known functional implications in the brainstem/diencephalon. The inclusion of exon 12 in the *Mag* transcript generates a premature stop codon and truncated protein product^45^. This is the mature form of the protein, S-MAG. When exon 12 is excluded the immature form, L-MAG, which has a domain involved in neuron ODC communication is translated. Healthy adult myelin requires the proper ratio of L- and S-Mag transcripts. Exon 12 inclusion is significantly increased in the brainstem/diencephalon of Q84 mice and rescued by ASO treatment (**Fig 6H**). Utilizing an antibody that recognizes only L-Mag, we orthogonally validated this finding at the protein level where L-Mag expression is significantly reduced in the brainstem of Q84 mice and rescued by ASO treatment (**Fig 6I-J**). This decrease is not due to a drop in total Mag protein levels (**Fig S12**) and represents the functional implications of alternative splicing dysregulation in SCA3. Future work is needed to determine whether Mag splicing is functionally important in SCA3 pathology, but this is a relevant example of how the splicing dysfunction and rescue shown herein could be relevant in SCA3. Regardless of the functional implications of splicing in SCA3, ASO treatment to rescue splicing changes in ODC, DCN, and Purkinje cells supports the use of splicing changes as a therapeutic biomarker. Further, conserved, rescuable splicing changes across polyglutamine repeat expansion models and vulnerable cell types indicate a putative driver of neurodegeneration that should be further characterized.

Together, these data point to conserved, rescuable splicing changes across polyglutamine repeat expansion models, impacting multiple affected tissues and vulnerable cell types, thereby implicating alternative splicing dysregulation as a putative driver of neurodegeneration that should be further characterized.

## Discussion

Despite a rapidly expanding body of literature supporting the presence of dysregulated RNA splicing in polyglutamine repeat expansion diseases^15,21–23,46,47^, there has been minimal validation of this phenomenon in patient tissue. We previously noted extensive splicing changes in the spinal cord of SCA3 patients^20^, and here sought to interrogate splicing changes in the more widely studied cerebellum. Our data revealed extensive disruption in cerebellar RNA processing, across all five categories of splicing events, enriched in SCA3 vulnerable cell types and functional pathways. To better study these splicing changes we confirmed their conservation in both transgenic and knock-in mouse models of SCA3. Both models showed severe splicing dysregulation affecting genes in the same pathways and cell types affected in patient tissue. Via a longitudinal transcriptomic analysis in our transgenic mouse model, we found that splicing dysregulation is dynamic and largely precedes differential gene expression. In line with previous work in SCA1^18,26^, we show that anti-ATXN3 ASO treatment rescues splicing changes in disease relevant pathways, positing alternative splicing as a relevant target engagement biomarker. Finally, we identify RBM45 as a putative contributor to splicing dysregulation in SCA3 due to its propensity to aggregate in disease vulnerable brain regions.

To our knowledge this study marks the first time RNA splicing dysregulation has been shown in the SCA3 patient cerebellum. This is an important finding considering the cerebellum is one of the most studied SCA3 vulnerable regions. While there is a growing body of literature supporting splicing dysregulation across vulnerable regions in several mouse models of SCA3^18–20,24^, it is imperative we confirm the therapeutic relevance of such findings in patient tissue. Our previous work identified massive splicing changes in SCA3 patient spinal cord^20^, which we believe to be a core site of disease pathology, however we felt it important to interrogate the cerebellum as it is one of the most widely studied brain regions in this disease. Interestingly, our data showed a paucity of differentially expressed genes in the SCA3 cerebellum. This finding contradicts that of the only other published SCA3 patient cerebellar sequencing dataset^48^; however, we utilize much stricter significance thresholds in our data to avoid the inherent variability associated with patient postmortem tissue. Excitingly, even with strict thresholds our data revealed widespread alternative splicing dysregulation in the patient cerebellum affecting genes in pathways known to be perturbed in SCA3 such as cytoskeletal function and nucleic acid metabolism^49–55^. These data are important justification for continued interrogation of alternative splicing in SCA3 and, more broadly, the CAG repeat expansion diseases. This line of research has potential as a therapeutic target and as a target engagement biomarker.

In line with previous work in the lab, we saw enrichment of splicing dysregulation in genes enriched in ODCs such as *Bcas1*, and *Mag* across our data sets^18,20^. Unfortunately, the functional implications of splicing changes in *Bcas1,* a marker of early myelinating ODCs, are unknown; however, it has been shown that loss of *Bcas1* causes impaired myelination akin to that seen in SCA3^56^. On the other hand, *Mag* exon 12 splicing observed in our transgenic SCA3 mice and previously in the SCA3 spinal cord changes the protein isoform between mature and immature forms previously implicated in myelination impairments and ataxic phenotypes^20,57–60^. Excitingly, we were able to confirm dysregulation of the ratio of L-Mag to total-Mag in the Brainstem of SCA3 mice and further showed a rescue of this protein level change after anti-*ATXN3* ASO treatment. This functional readout of splicing mirrors the ODC maturation deficit in SCA3, justifying further work interrogating if such splicing changes are responsible for the observed deficit, or merely a byproduct of it.

In addition to ODCs, we found enrichment of splicing changes in SCA3 cerebellar neuron populations including Purkinje Neurons and the DCN. Previous work in SCA1 mice provides evidence of ion channel splicing changes in cerebellar neurons^18,26^. We did not see these changes in the cerebellum of our SCA3 mouse models, where splicing changes were enriched in genes involved in neuronal structure. Considering the overt pathological and functional connectivity differences between Purkinje cells in SCA1 and SCA3 these data are not surprising^41^.

Given the centrality of dysregulated alternative splicing in transcriptomic dysfunction across patient material and multiple murine models of SCA3, we sought to investigate the mechanistic link between mutant ATXN3 and splicing dysfunction. This investigation yielded the RNA binding protein and splicing factor RBM45 as a putative mechanistic contributor to splicing dysfunction in SCA3. Further molecular studies need to be done to confirm, but the RBM45 aggregation observed in SCA3 mouse cerebellum may come from sequestration in repeat expanded *Atxn3* mRNA. This sequestration could lead to the massive splicing dysregulation observed in our tissue as RBM45 both directly regulates splicing and recruits other RNA binding proteins that partake in splicing^42^. This mechanism also warrants further investigation as it would apply not only to SCA3 but other polyglutamine repeat expansion diseases, such as SCA1 and Huntington’s, in which splicing dysregulation has been observed^18,21–23,25–27^. RBM45 aggregation has previously been observed in patient tissue from Alzheimer’s, ALS, and FTD^43^. This connection between SCA3 and more traditional spliceopathies such as ALS and FTD emphasizes the importance of understanding the splicing changes we observe in SCA3 and more broadly across CAG repeat expansion disorders.

The ability of anti-*ATXN3* ASO treatment to rescue conserved splicing changes in SCA3 vulnerable cell types provides critical support for RNA splicing as a target engagement biomarker while also warranting further investigation of therapeutics targeting splicing. Regardless of whether splicing dysregulation is a driver or byproduct of SCA3 disease processes, it holds promise as a target engagement biomarker for future studies. Previous studies with the anti-*ATXN3* ASO used to generate the data in this study have shown rescue of motor impairments, ATXN3 nuclear aggregation, and ODC maturation impairments in SCA3 mice^31^. Our data shows that splicing rescue occurs alongside this, indicating its reversibility when the disease protein is silenced. We do not show pre-symptomatic splicing changes in this paper; however previous work has shown major splicing changes before the onset of motor impairment in another SCA3 KI mouse model^18^. In tandem, these findings support the use of RNA splicing as a biomarker in therapeutic studies of SCA3, a finding consistent with previous studies investigating a variety of therapeutic modalities and behavioral interventions in murine models of CAG expansion SCAs^18,19,26,61^.

These studies emphasize alternative splicing as a pathology affecting SCA3 vulnerable regions and cell types. The presence of splicing dysfunction across multiple mouse models and SCA3 patient tissue justifies further investigation into splicing as a biomarker and potential therapeutic target. While our studies provide correlative support for splicing as a driver of disease in SCA3 a more thorough causative study is needed before directly targeting the process of alternative splicing dysregulation as a therapeutic target. Overall, this research positions splicing dysregulation as a conserved and rescuable pathology in SCA3 mouse models and patient tissue. These findings provide support for future investigation into the mechanisms connecting repeat expanded ATXN3, RNA splicing, and disease phenotypes in SCA3.

## Supporting information

Supplementary Figures and Raw WB

## Data availability

RNA Sequencing data generated in this manuscript is available through the gene expression omnibus under accession numbers GSE347810 (Human RNA-Seq) and GSE347811 (Mouse RNA-Seq). Publicly available RNA-Seq data utilized in this manuscript is available under accession number GSE261670. All other data from these studies can be made available by reasonable request.

All code used for analysis can be found at the following GitHub repositories: Rescue analysis: https://github.com/Bendycar/spliceRescue

Single-cell enrichment: https://github.com/Bendycar/single_cell_expression

## Acknowledgements

The authors thank members of the McLoughlin and Shorrock laboratories and The RNA Institute, for their valuable input and discussions. We thank Robert Merritt at the RNA Institute Next Generation Transcriptomic Facility at the University at Albany for performing RNA sequencing. Thank you to Ionis Pharmaceuticals for providing ASO-5.

## Funding

JE F31 NS145373

HSM R01 NS122751, NS140063

HKS R01 NS135254, K99/R00 NS124994 and State University of New York at Albany institutional start-up funds.

## Competing interests

The authors report no competing interests.

## Supplementary material

***Table S1****: sample information for RNA sequencing of human (sheet 1), KI mice (sheet 2) and YAC 84Q mice (sheet 3), immunofluorescence of YAC 84Q mice (sheet 4) and protein blotting of YAC 84Q mice (sheet 5)*.

***Table S2****: human and KI mice RNA sequencing results for differential gene expression and the 5 different splicing event classes reported by rmats (11 excel sheets in total)*.

***Table S3****: 5 different splicing event classes reported by rmats for YAC 84Q 8-week Brainstem analysis (5 excel sheets in total)*.

***Table S4****: 5 different splicing event classes reported by rmats for YAC 84Q 8-week Cerebellum analysis (5 excel sheets in total)*.

***Table S5****: 5 different splicing event classes reported by rmats for YAC 84Q 16-week Brainstem analysis and ASO rescue analysis (10 excel sheets in total)*.

***Table S6****: 5 different splicing event classes reported by rmats for YAC 84Q 16-week Cerebellum analysis and ASO rescue analysis (10 excel sheets in total)*.

***Table S7****: 5 different splicing event classes reported by rmats for YAC 84Q 65-week Brainstem analysis (5 excel sheets in total)*.

***Table S8****: 5 different splicing event classes reported by rmats for YAC 84Q 65-week Cerebellum analysis (5 excel sheets in total)*.

***Table S9****: complete gene ontology enrichment analysis output for all panels presenting gene ontology enrichment in the main manuscript and supplemental figures (14 excel sheets in total)*.

## Notes

### Competing Interest Statement

The authors have declared no competing interest.

