## Supplementary Figures and Raw WB for "Dysregulation of RNA splicing as a rescuable hallmark of disease vulnerability in SCA3"

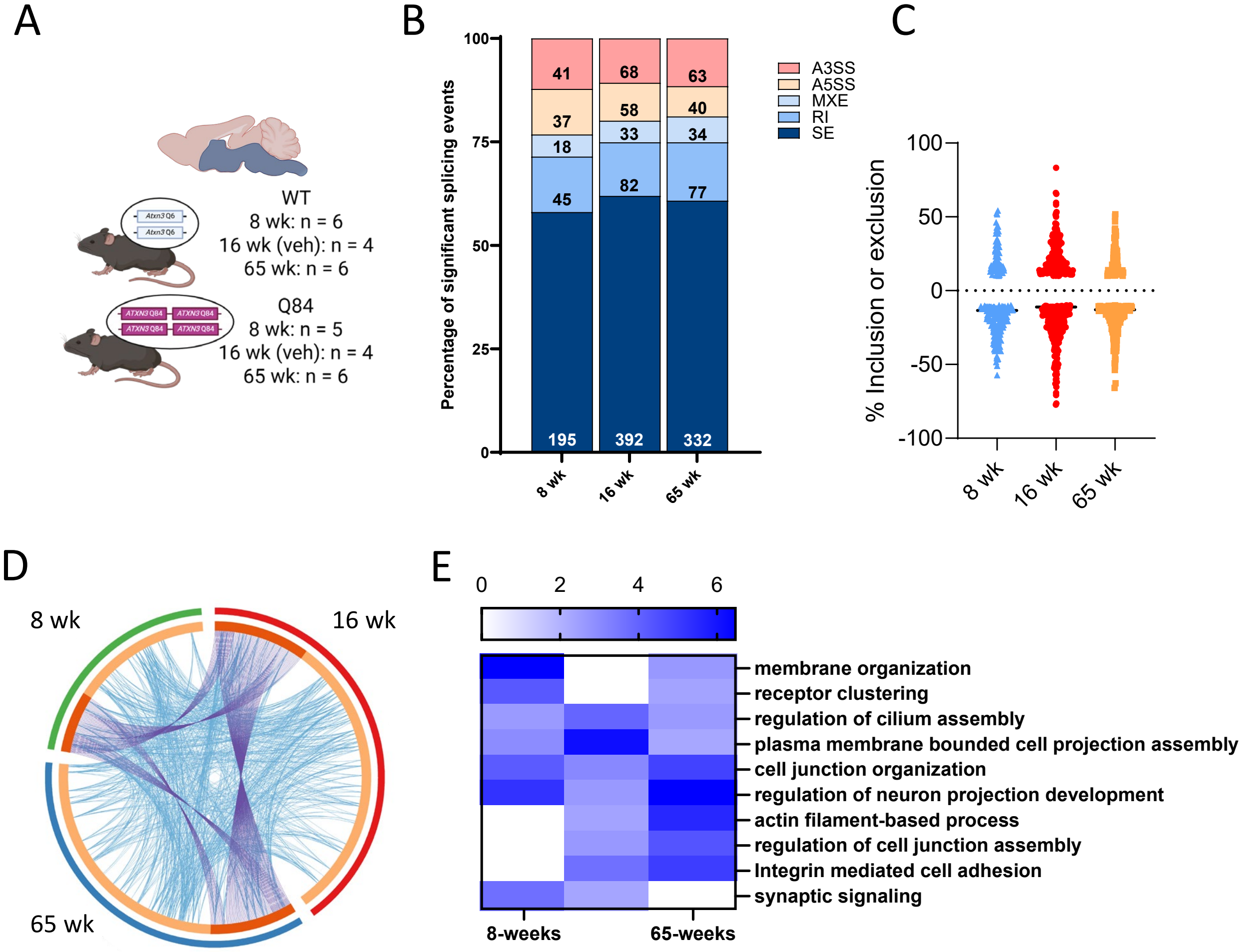


**Figure S1.** Prominent early and progressive splicing dysregulation is evident in SCA3 transgenic mouse brainstem/diencephalon (BS/Dien). **A)** Experimental schematic with sample sizes for wild type (WT) and YAC Q84 (Q84) mice at each timepoint. **B)** Percentage of significant alternative splicing events including alternative 3’ splice site (A3SS), alternative 5’ splice site (A5SS), mutually exclusive exons (MXE), retained intron (RI), and skipped exon (SE) as a proportion of all significant splicing events in 8-, 16-, and 65-week Q84 BS/Dien datasets. **C)** Percentage of exon inclusion (positive) or exclusion (negative) for significant SE events in each dataset. **D)** Plot depicting gene overlap (purple lines) and functional overlap (blue) of SE event genes in all Q84 BS/Dien data sets. **E)** Top gene ontology (GO) terms derived from significant SE events across all timepoints. (Significant events defined as FDR $< 0.05$ and $\Delta$PSI $> 10\%$).

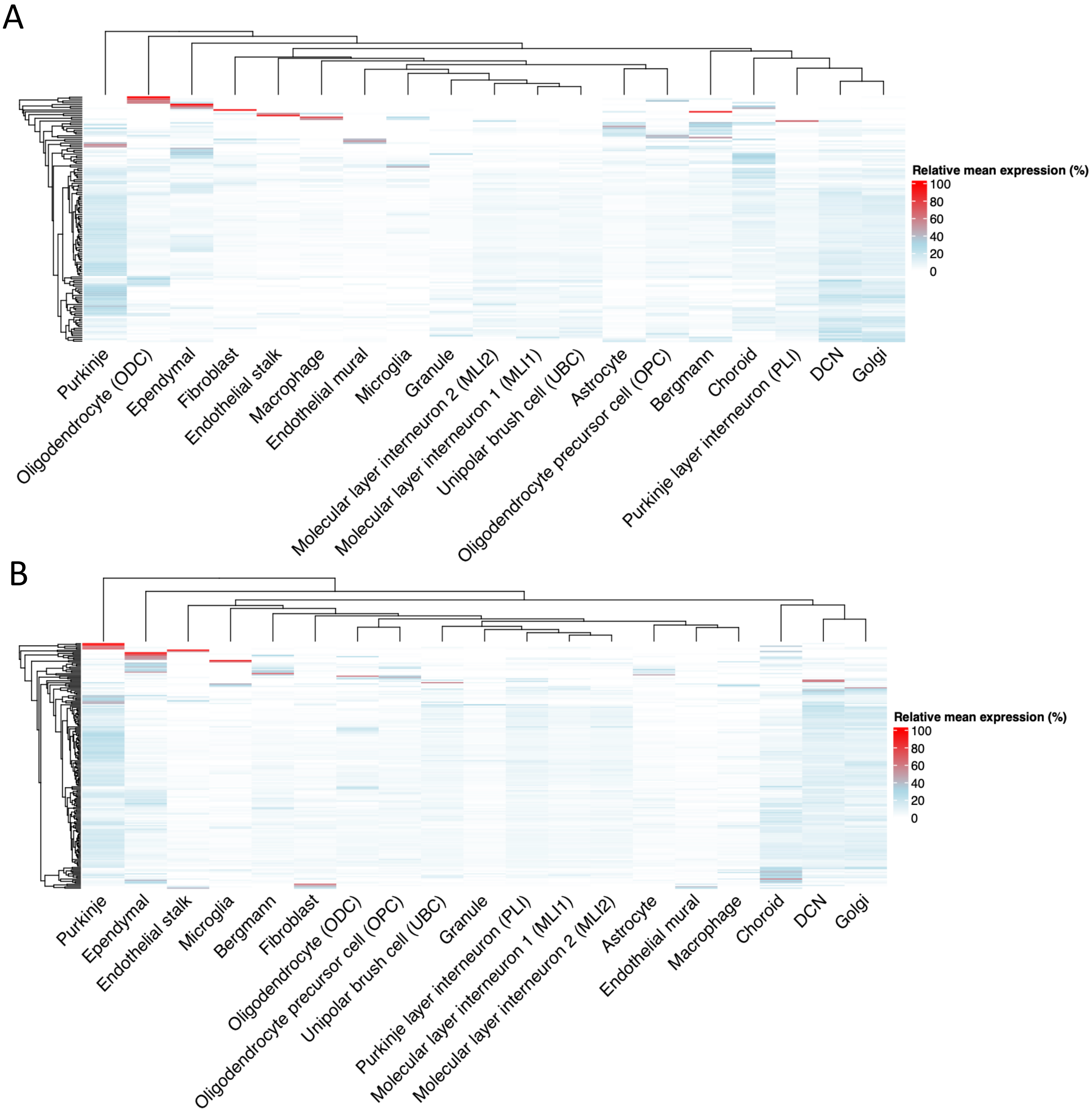


**Figure S2.** Skipped exon events in the SCA3 cerebellum affect genes enriched in neuron and oligodendrocyte populations. **A)** Cell type enrichment of significant SE event genes in the 8-week Q84 mouse cerebellum based on the Allen Institute’s Brain Cell Atlas. **B)** Cell type enrichment of significant SE event genes in the 65-week Q84 mouse cerebellum based on the Allen Institute’s Brain Cell Atlas. (Significant events defined as FDR $< 0.05$ and $\Delta$PSI $> 10\%$).

A

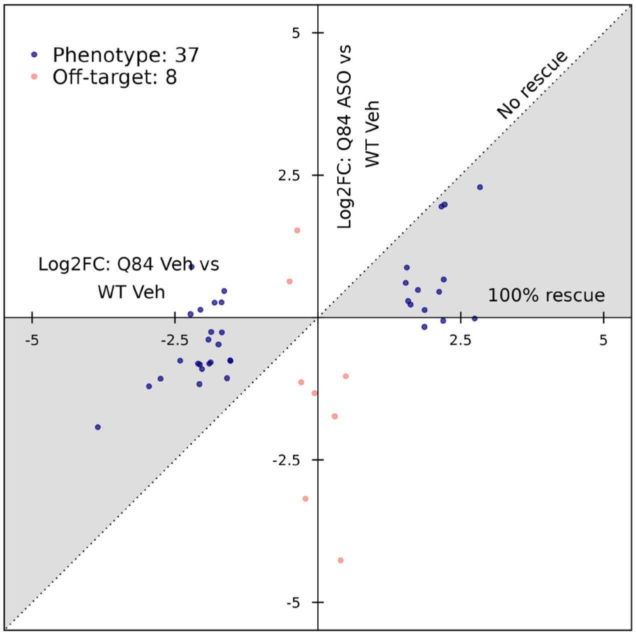


**Figure S3.** ASO rescues differential gene expression in the brainstem. **A)** Plot comparing Log2FoldChange from WT veh vs Q84 veh and WT veh vs Q84 ASO comparisons depicts rescued versus off target DEGs in the brainstem/diencephalon.

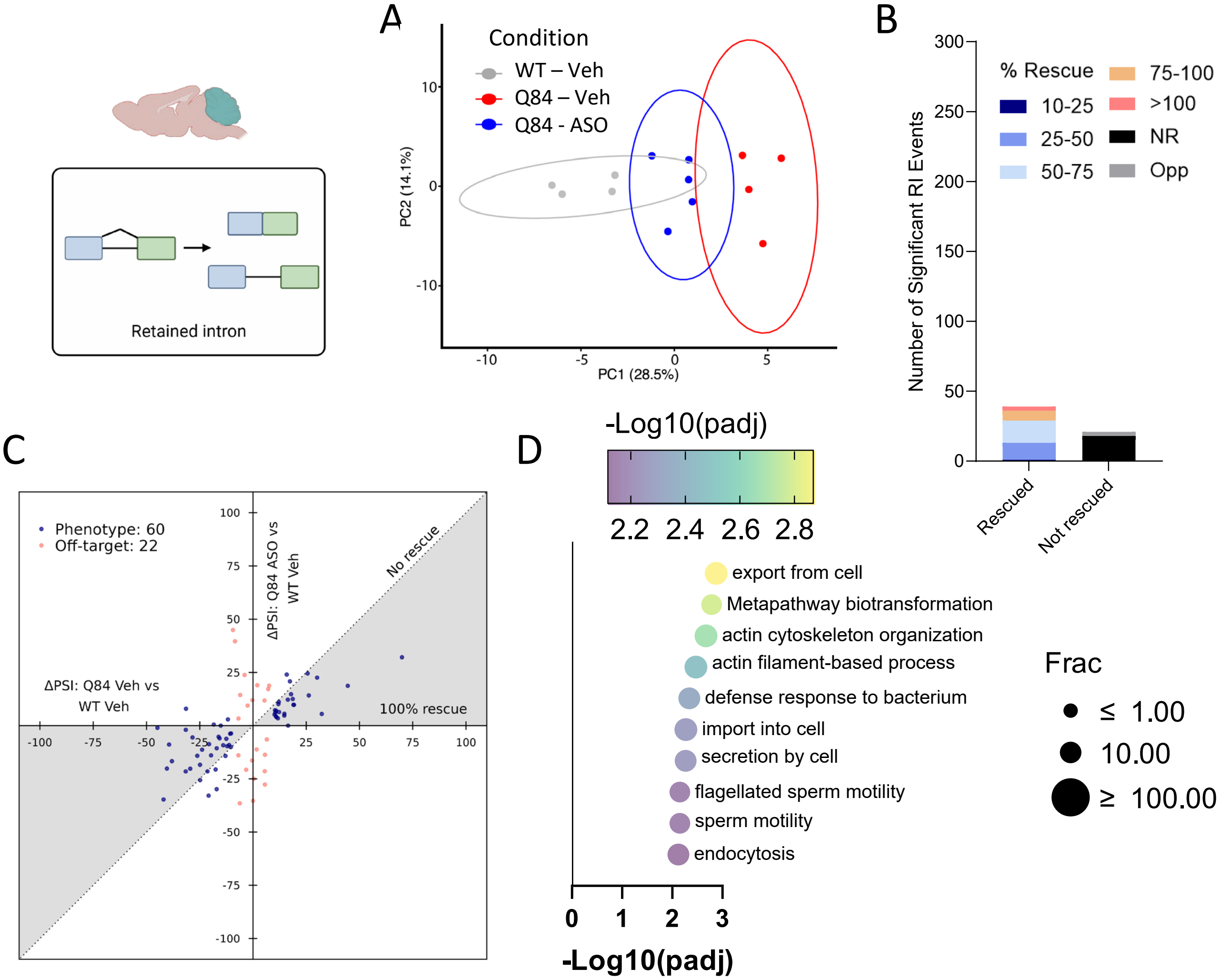


**Figure S4.** Anti-*Atxn3* ASO treatment rescues retained intron (RI) events in the cerebellum of SCA3 mice. **A)** Principal component analysis (PCA) plot based on significant RI events in 16 wk WT veh, Q84 veh, and Q84 ASO cerebellum samples. **B)** Bar plot categorizing RI events significantly dysregulated in Q84 veh cerebellum by whether ASO treatment rescued them and the percent rescue. **C)** Plot comparing Q84 veh and WT ΔPSI and Q84 veh and Q84 ASO ΔPSI depicts rescued versus off target events in the cerebellum. **D)** Top gene ontology (GO) terms derived from ASO rescued RI events in the cerebellum.

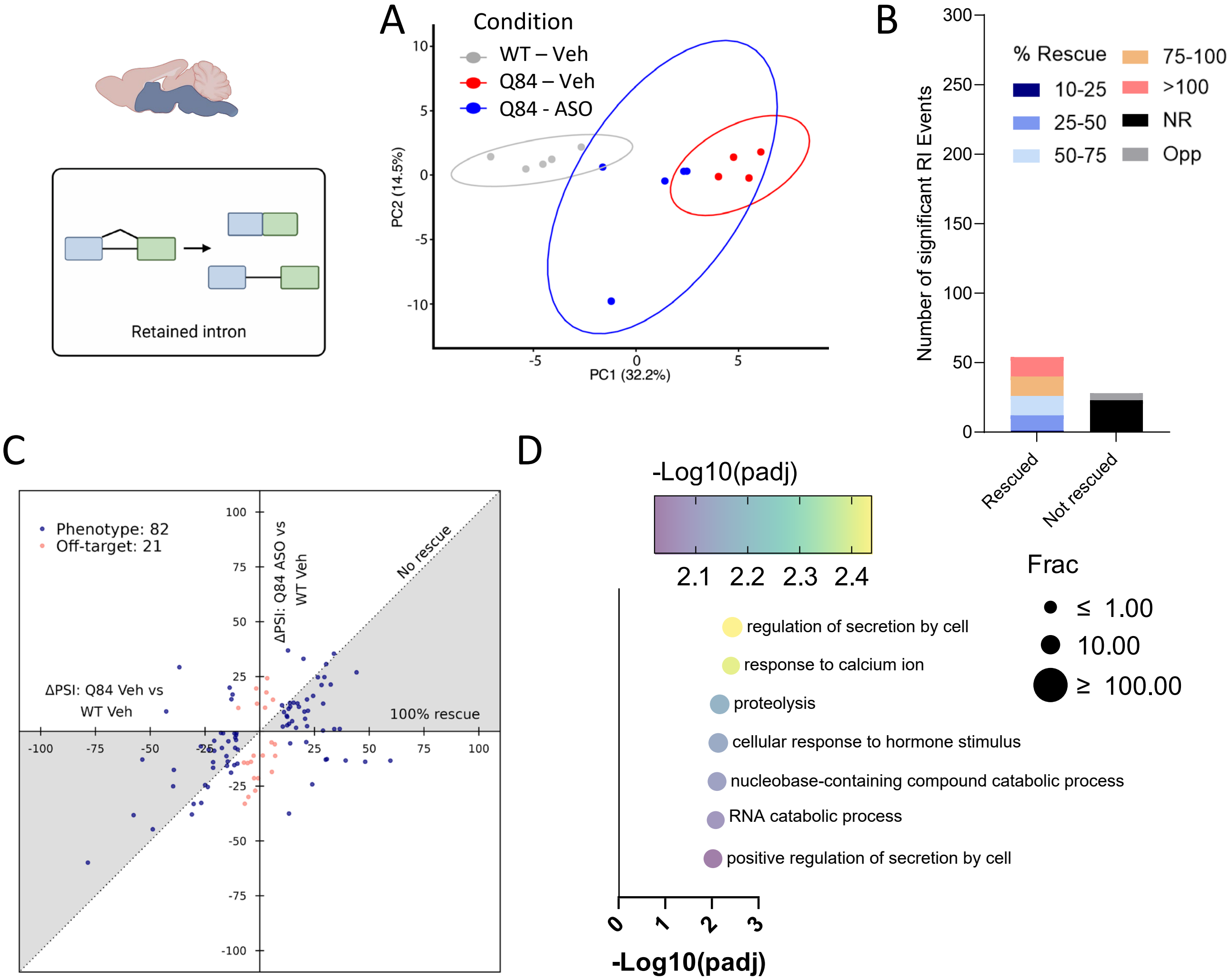



**Figure S5.** Anti-*Atxn3* ASO treatment rescues retained intron (RI) events in the brainstem/diencephalon (BS/Dien) of SCA3 mice. **A)** Principal component analysis (PCA) plot based on significant RI events in 16 wk WT veh, Q84 veh, and Q84 ASO BS/Dien samples. **B)** Bar plot categorizing RI events significantly dysregulated in Q84 veh BS/Dien by whether ASO treatment rescued them and the percent rescue. **C)** Plot comparing Q84 veh and WT ΔPSI and Q84 veh and Q84 ASO ΔPSI depicts rescued versus off target events in the BS/Dien. **D)** Top gene ontology (GO) terms derived from ASO rescued RI events in the BS/Dien.

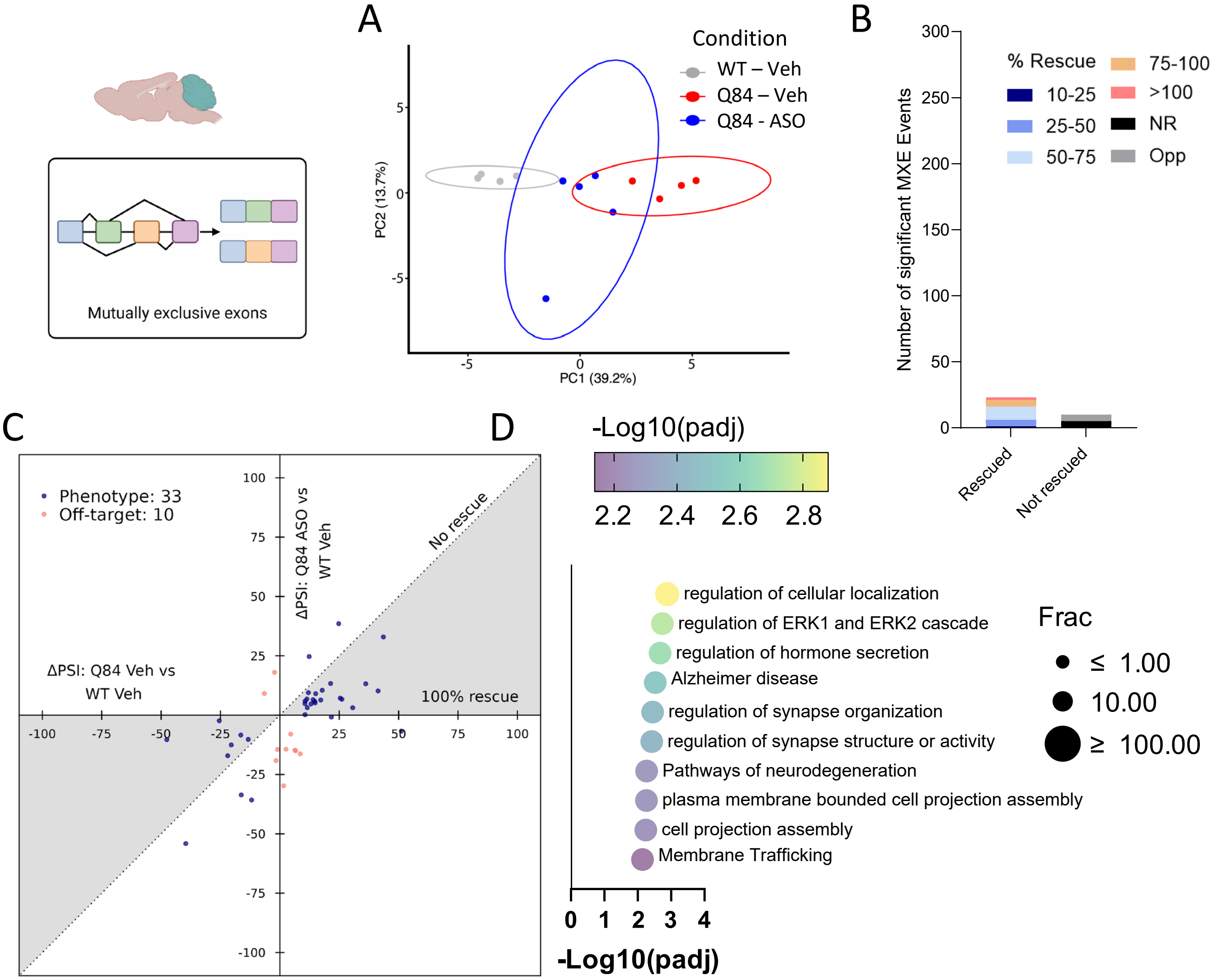


**Figure S6.** Anti-*Atxn3* ASO treatment rescues mutually exclusive exon (MXE) events in the cerebellum of SCA3 mice. **A)** Principal component analysis (PCA) plot based on significant MXE events in 16 wk WT veh, Q84 veh, and Q84 ASO cerebellum samples. **B)** Bar plot categorizing MXE events significantly dysregulated in Q84 veh cerebellum by whether ASO treatment rescued them and the percent rescue. **C)** Plot comparing Q84 veh and WT ΔPSI and Q84 veh and Q84 ASO ΔPSI depicts rescued versus off target events in the cerebellum. **D)** Top gene ontology (GO) terms derived from ASO rescued MXE events in the cerebellum.

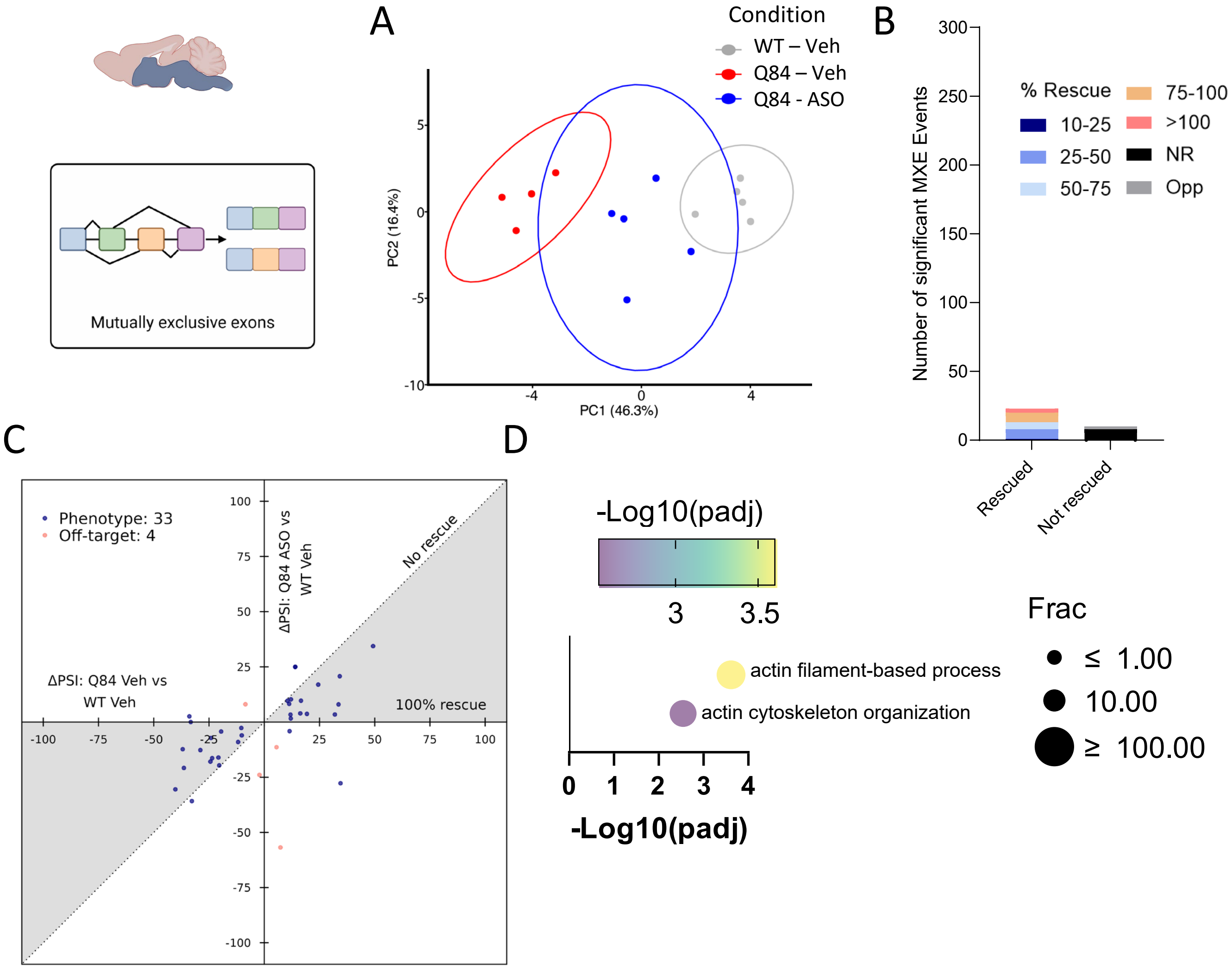


**Figure S7.** Anti-*Atxn3* ASO treatment rescues mutually exclusive exon (MXE) events in the brainstem/diencephalon (BS/Dien) of SCA3 mice. **A)** Principal component analysis (PCA) plot based on significant MXE events in 16 wk WT veh, Q84 veh, and Q84 ASO BS/Dien samples. **B)** Bar plot categorizing MXE events significantly dysregulated in Q84 veh BS/Dien by whether ASO treatment rescued them and the percent rescue. **C)** Plot comparing Q84 veh and WT ΔPSI and Q84 veh and Q84 ASO ΔPSI depicts rescued versus off target events in the BS/Dien. **D)** Top gene ontology (GO) terms derived from ASO rescued MXE events in the BS/Dien.

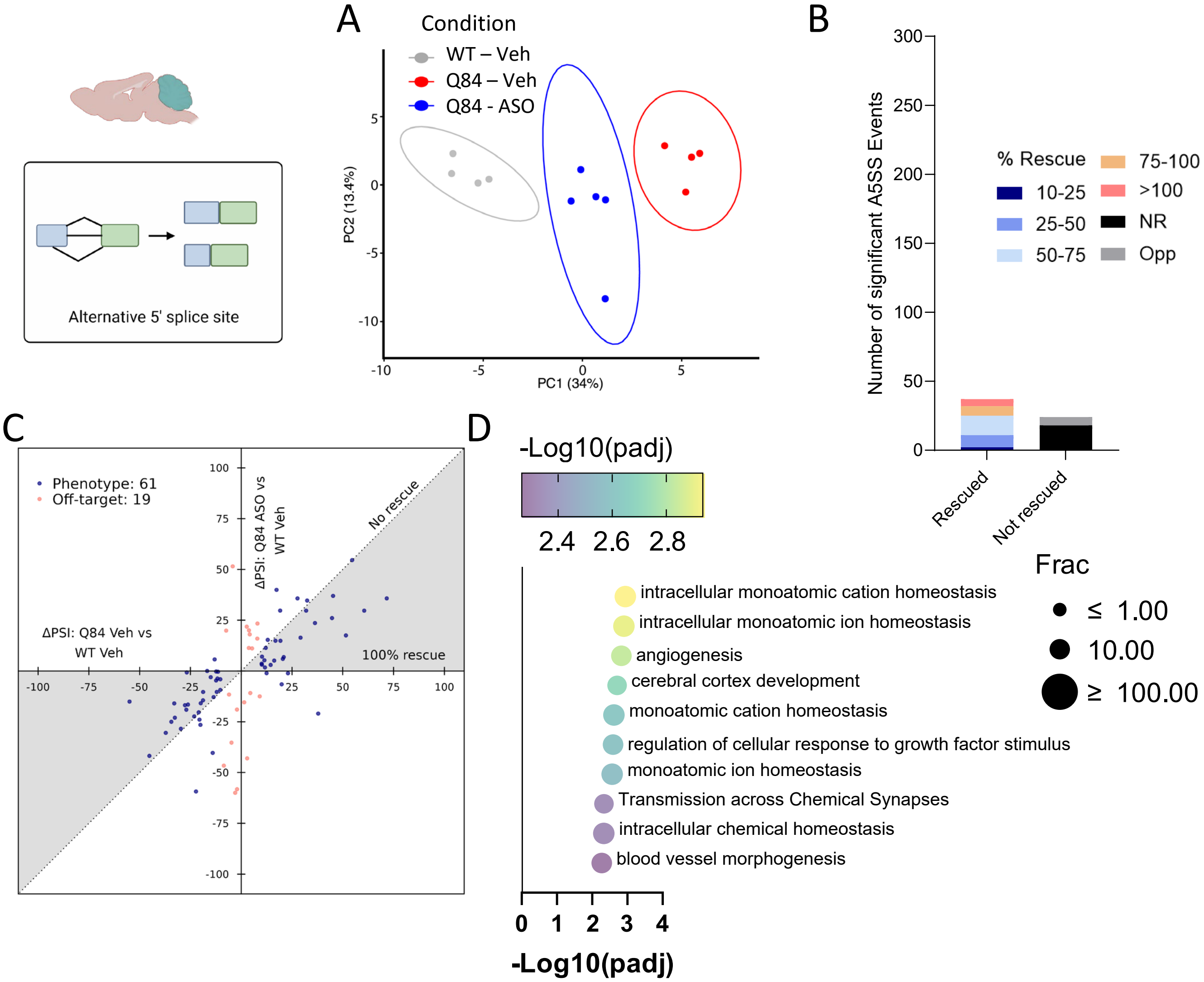



**Figure S8.** Anti-*Atxn3* ASO treatment rescues alternative 5’ splice site (A5SS) events in the cerebellum of SCA3 mice. **A)** Principal component analysis (PCA) plot based on significant A5SS events in 16 wk WT veh, Q84 veh, and Q84 ASO cerebellum samples. **B)** Bar plot categorizing A5SS events significantly dysregulated in Q84 veh cerebellum by whether ASO treatment rescued them and the percent rescue. **C)** Plot comparing Q84 veh and WT ΔPSI and Q84 veh and Q84 ASO ΔPSI depicts rescued versus off target events in the cerebellum. **D)** Top gene ontology (GO) terms derived from ASO rescued A5SS events in the cerebellum.

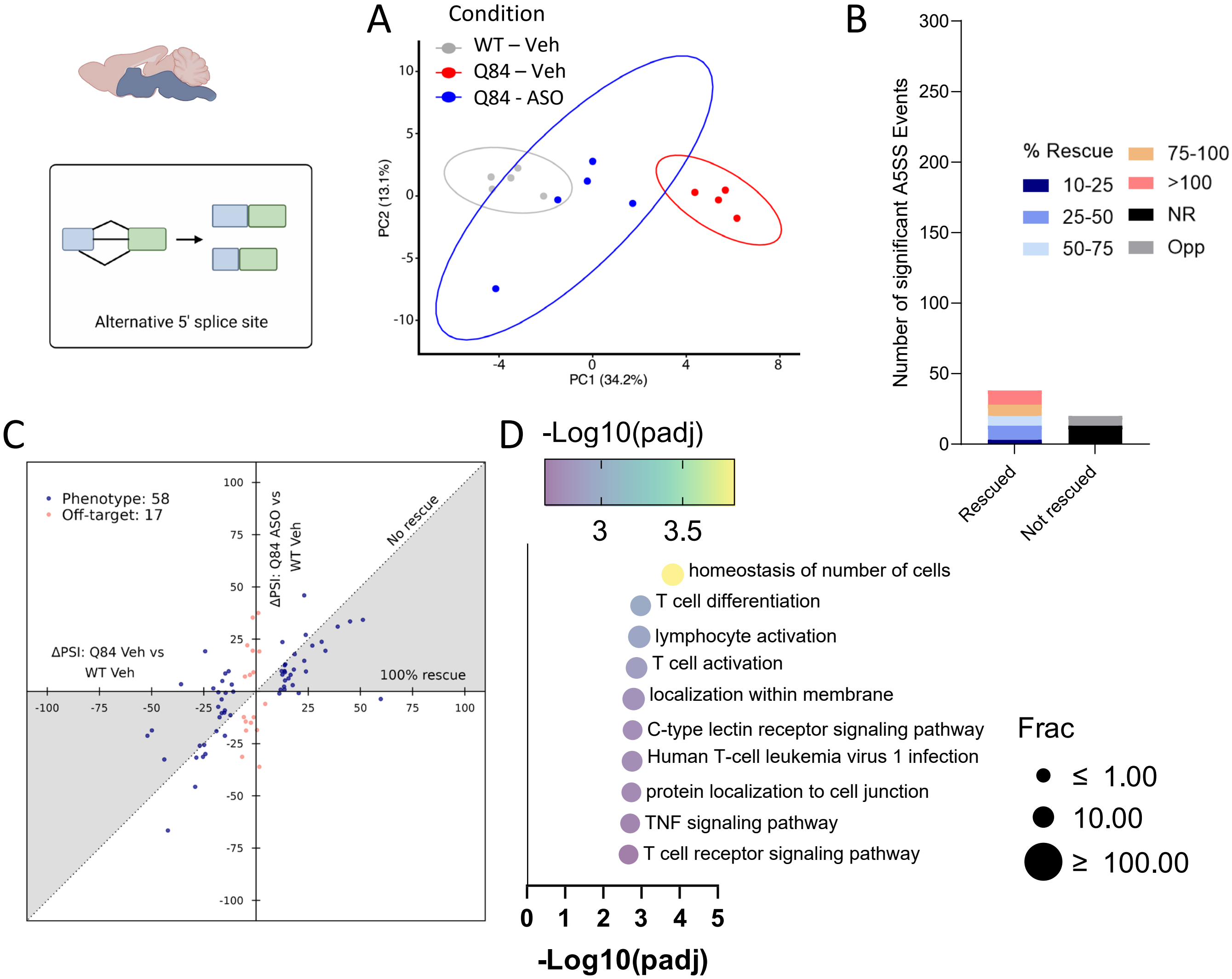


**Figure S9.** Anti-*Atxn3* ASO treatment rescues alternative 5’ splice site (A5SS) events in the brainstem/diencephalon (BS/Dien) of SCA3 mice. **A)** Principal component analysis (PCA) plot based on significant A5SS events in 16 wk WT veh, Q84 veh, and Q84 ASO BS/Dien samples. **B)** Bar plot categorizing A5SS events significantly dysregulated in Q84 veh BS/Dien by whether ASO treatment rescued them and the percent rescue. **C)** Plot comparing Q84 veh and WT ΔPSI and Q84 veh and Q84 ASO ΔPSI depicts rescued versus off target events in the BS/Dien. **D)** Top gene ontology (GO) terms derived from ASO rescued A5SS events in the BS/Dien.

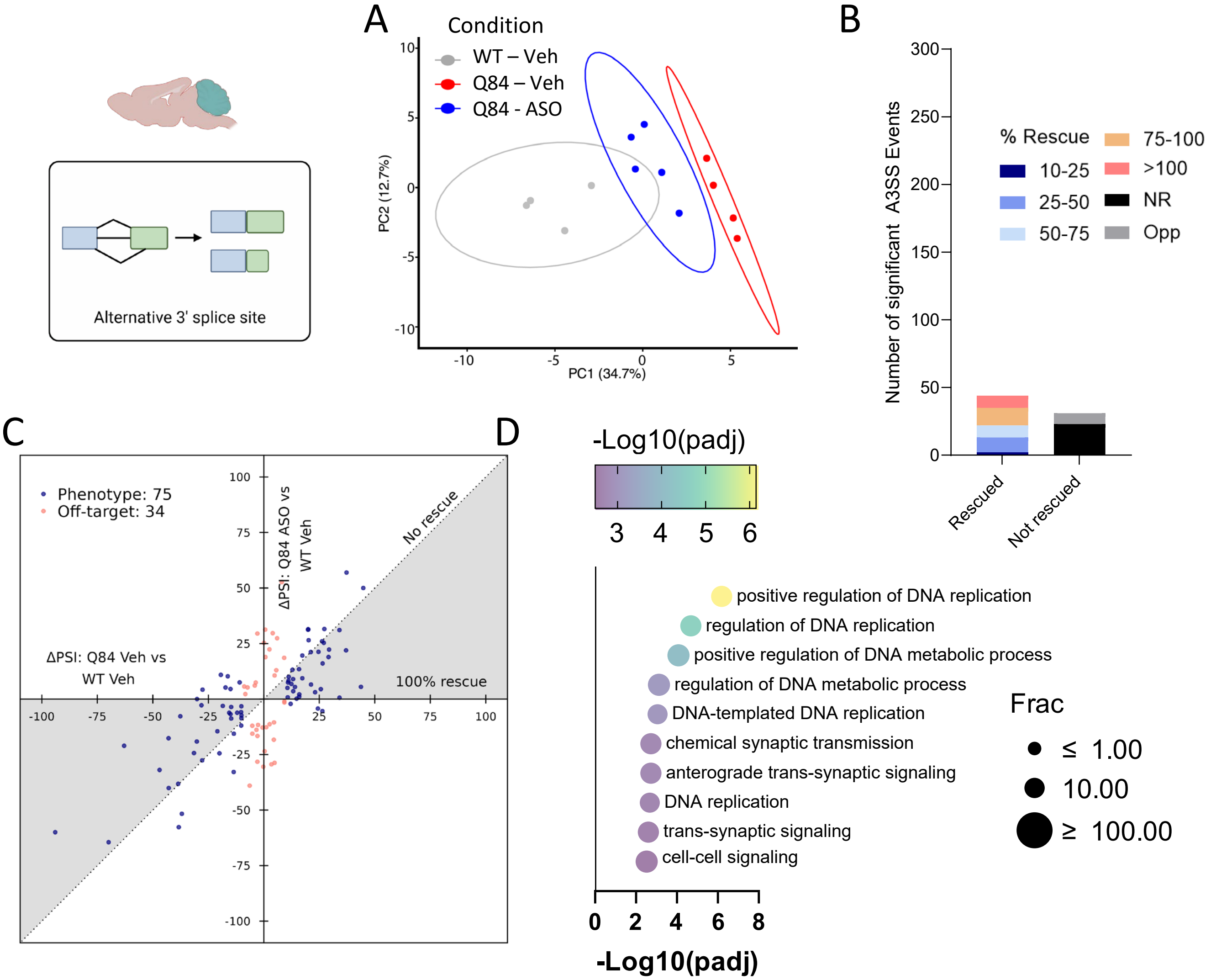



**Figure S10.** Anti-*Atxn3* ASO treatment rescues alternative 3’ splice site (A3SS) events in the cerebellum of SCA3 mice. **A)** Principal component analysis (PCA) plot based on significant A3SS events in 16 wk WT veh, Q84 veh, and Q84 ASO cerebellum samples. **B)** Bar plot categorizing A3SS events significantly dysregulated in Q84 veh cerebellum by whether ASO treatment rescued them and the percent rescue. **C)** Plot comparing Q84 veh and WT ΔPSI and Q84 veh and Q84 ASO ΔPSI depicts rescued versus off target events in the cerebellum. **D)** Top gene ontology (GO) terms derived from ASO rescued A3SS events in the cerebellum.

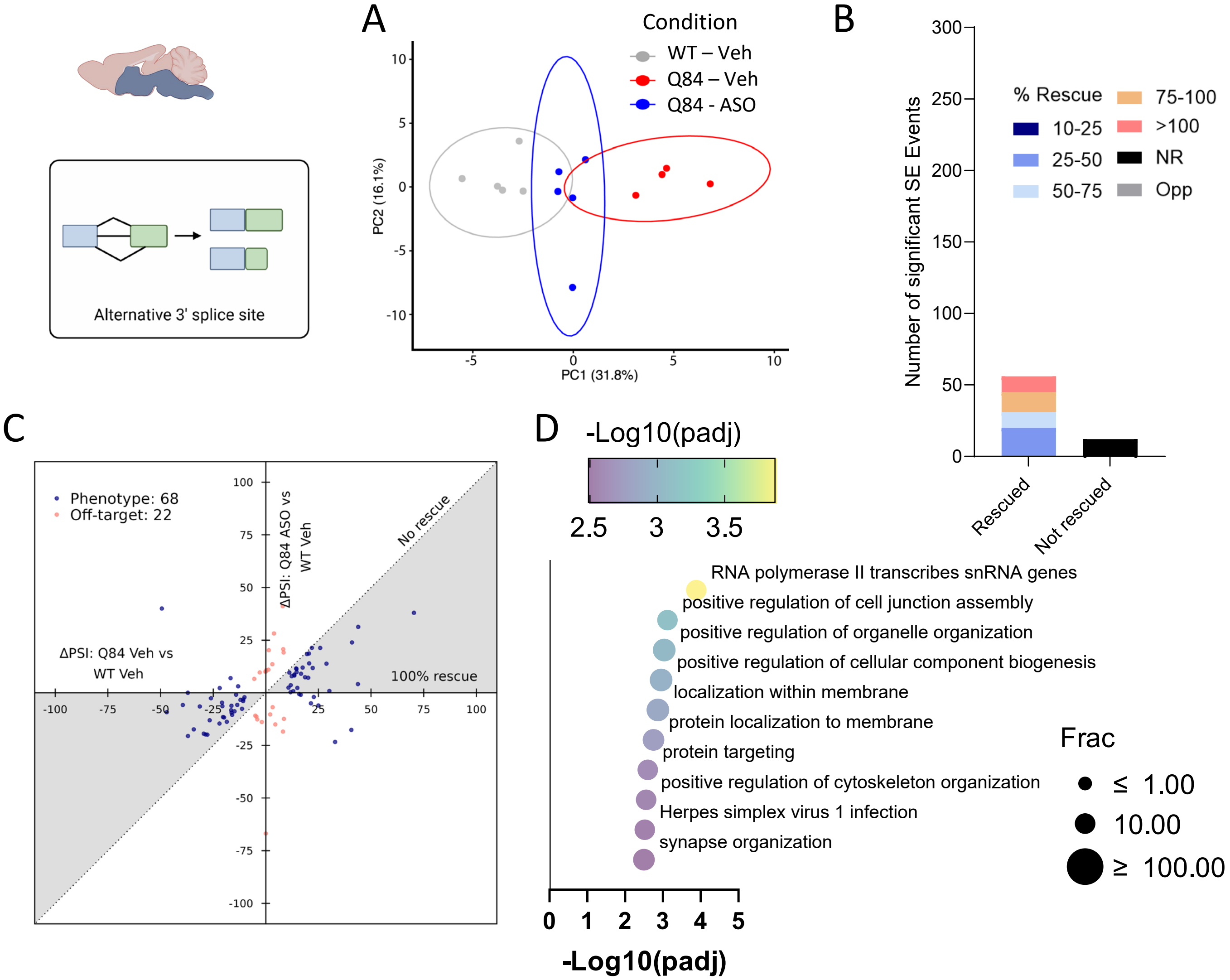



**Figure S11.** Anti-*Atxn3* ASO treatment rescues alternative 3’ splice site (A3SS) events in the brainstem/diencephalon (BS/Dien) of SCA3 mice. **A)** Principal component analysis (PCA) plot based on significant A3SS events in 16 wk WT veh, Q84 veh, and Q84 ASO BS/Dien samples. **B)** Bar plot categorizing A3SS events significantly dysregulated in Q84 veh BS/Dien by whether ASO treatment rescued them and the percent rescue. **C)** Plot comparing Q84 veh and WT ΔPSI and Q84 veh and Q84 ASO ΔPSI depicts rescued versus off target events in the BS/Dien. **D)** Top gene ontology (GO) terms derived from ASO rescued A3SS events in the BS/Dien.

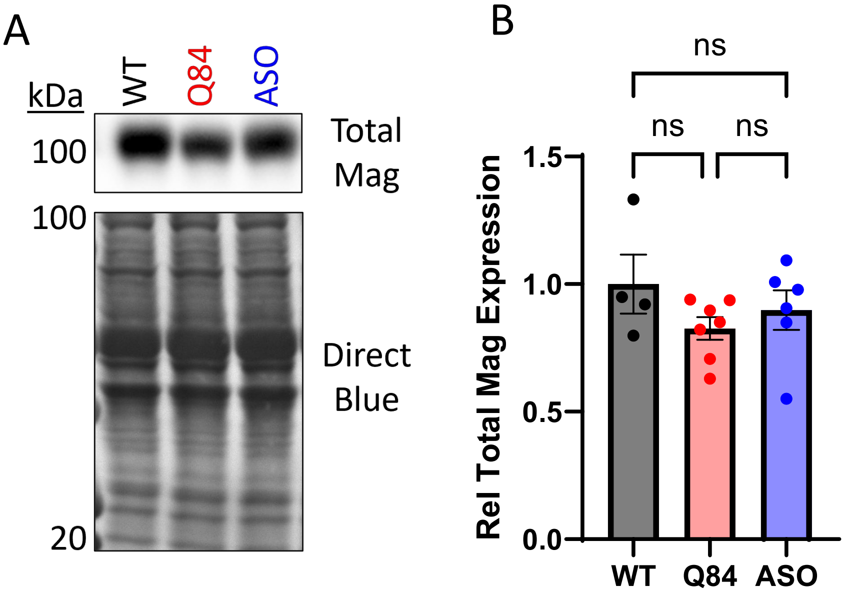


**Figure S12.** Total Mag peptide levels are unchanged in the Q84 brainstem. **A)** Representative western blot for total Mag peptides in 16 wk WT (veh), Q84 (veh), and Q84 ASO treated mice. **B)** Quantification of total Mag peptides in 16 wk WT (veh), Q84 (veh), and Q84 ASO treated mice (One-way ANOVA).

### Direct Blue

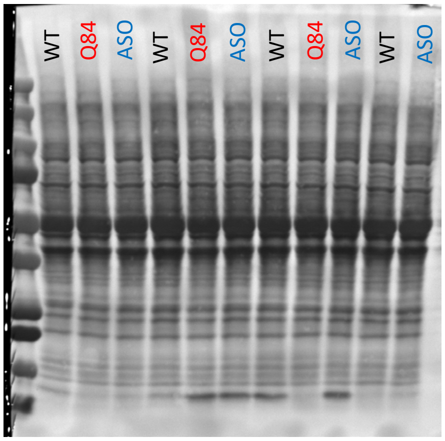


### L-Mag

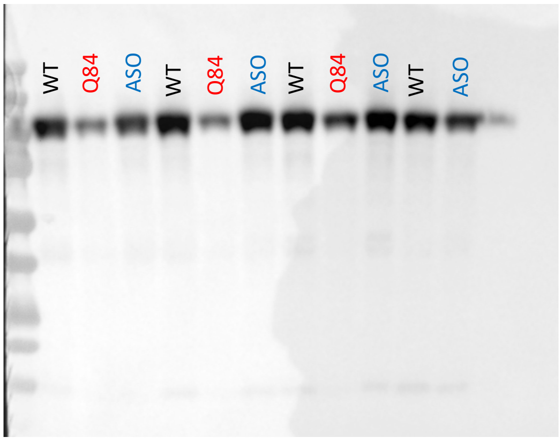


### Total Mag

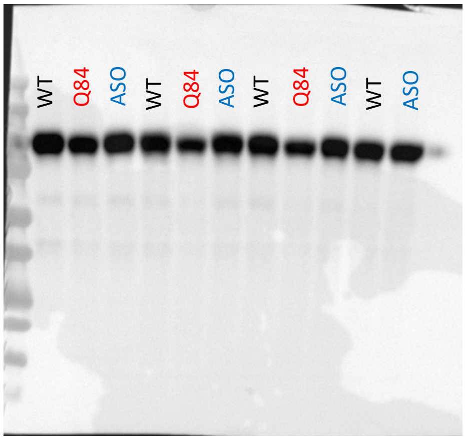

### Direct Blue

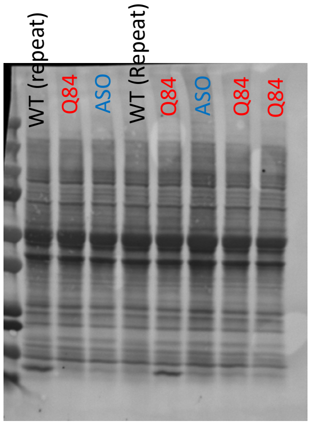


### L-Mag

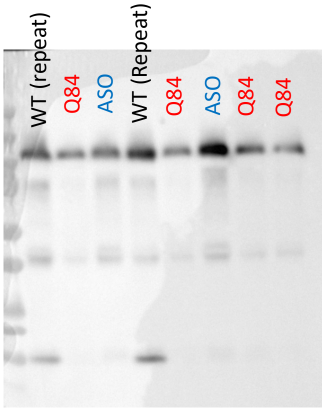


### Total Mag

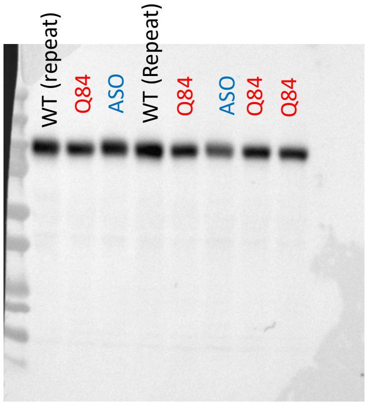
